# Regulation-compliant pesticide concentrations amplify heatwave lethality in ectotherms

**DOI:** 10.64898/2026.11.30.770194

**Authors:** Micha Wehrli, Ann Sofie Aust, Johannes Raths, Annika Mangold-Döring, Andreas Focks, Adrian Meyer, Stine Slotsbo, Miriam Langer, Martin Holmstrup

## Abstract

Pesticide safety thresholds are currently derived from assessments conducted at constant, benign temperatures, leaving it unclear whether they remain protective under the extreme heat events increasingly driven by climate change. We show that a field-realistic pesticide mixture, at concentrations compliant with European regulations, lowers the critical temperature (Tc) by up to 1.5 °C in the soil ectotherm *Folsomia candida*. Above Tc, thermal injury outpaces cellular repair, substantially accelerating mortality under heat stress across multiple temperature regimes. A mechanistic damage-repair model linked pesticide exposure to reduced thermal tolerance and reproduced the observed responses under dynamic temperature conditions. A synthesis of published data from diverse ectotherms, mostly tested at much higher concentrations, showed a comparable loss of thermal tolerance, suggesting that the mechanism applies across taxa and is not restricted to high exposure. Applied to European soil temperature records, this mechanism predicts that pesticide residues expanded the area of thermally at-risk soils by approximately 390,000 km² in 2026, equivalent to roughly 71% of the area of France, with further increases expected under continued warming. These findings indicate that current chemical risk and thermal tolerance assessments may systematically underestimate ecological risk under climate warming.

## Introduction

Anthropogenic global warming has passed the 1.5 °C mark and is expected to continue rising in the near future ^1^. Current climate models suggest that the intensity and frequency of heatwaves have increased and will continue to do so, as will daily and seasonal peak temperatures ^2^, leading to rises in soil temperatures. It is predicted that the latter will climb at a faster rate than air temperatures and soil organisms are thus threatened by heat, even though soils are often considered more thermally buffered than above-ground habitats ^3,4^.

Concurrently with climatic changes, the anthropogenic release of novel synthetic compounds is increasing yearly ^5^. The global inventory of chemicals includes up to 300,000 different substances ^6^ - among them 3.7 million tons of plant protection pesticides (2023 production) ^7^. Pesticides accumulate in all of Earth’s compartments, particularly in soils ^8–12^, as well as in biota ^13–17^. Pesticides are not restricted to arable land; their residues have recently been detected in woodlands, grasslands and croplands in 26 European countries, affecting soil biodiversity ^18^.

Both these stressors, climate warming and pesticides, are unequivocal threats to global biodiversity by undermining ecosystem services and function ^18^, yet their interactive effects remain understudied, warranting thorough investigation. How will organisms cope with combined stressors? Current chemical risk assessment provides little guidance, as regulatory hazard testing is conducted almost exclusively under constant, benign temperatures ^19^. Are the resulting pesticide safety thresholds sufficiently protective under extreme, yet increasingly realistic, future conditions?

A comprehensive assessment of stressor effects should acknowledge that both stressor intensity (e.g., the temperature or the pesticide concentration) and exposure duration contribute to the damage accumulated in the organism. For ectothermic animals subjected to thermal stress, the Thermal Death Time (TDT) framework provides a thorough assessment of cellular injury accumulation over time; it has found wide applications in the projection of climate change consequences for biota ^20–24^. The TDT framework describes the balance between the harmful effects of high temperature and cellular repair processes, which together define a critical boundary temperature (“Critical Temperature”; *T_c_*) above which the rate of injury accumulation exceeds the repair rate ^20^. Conversely, when temperature is below *T_c_* (in the “permissive temperature range”), cellular homeostasis is maintained, allowing normal biological functions (i.e., movement, feeding, growth, reproduction, etc.).

Like TDT, the General Unified Threshold Model of Survival (GUTS) framework provides a model for toxicant injury dynamics over time ^25,26^. Recently, the GUTS framework has been used to integrate combined thermal and single-substance toxicant effects, while also considering cellular repair mechanisms and providing a good prediction of injury accumulation across different thermal scenarios ^27^. We argue that toxicant-induced cellular repair processes are a drain on homeostatic capacity, resulting in increased thermal injury accumulation even at temperatures just above *T_c_* (Fig. 1 for a conceptual overview). Accordingly, organisms exposed to toxicants such as pesticides may become less heat-tolerant, indicated by a downwards shift in *T*_c_ ^28^.

**Fig. 1.**
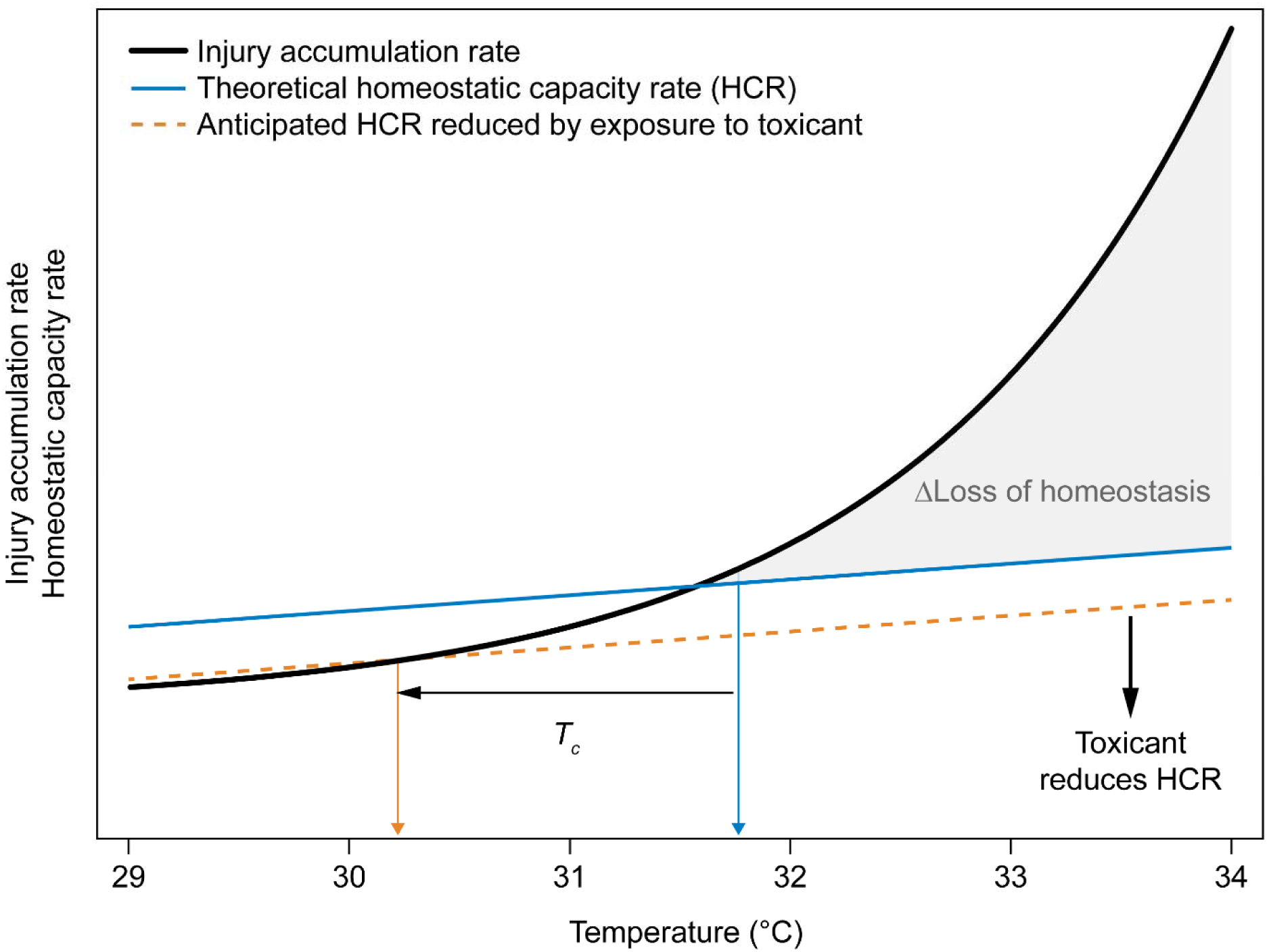
Hypothetical Homeostatic Capacity Rate Reduction Framework. The thermal injury accumulation rate (solid black curve; the inverse of Lt_50_) is balanced by a capacity for cellular homeostatic maintenance (solid blue line). The homeostatic capacity rate (HCR) describes the ability of an organism to sustain and repair cellular damage by restoring and maintaining internal stability (homeostasis) in response to internal or external stressors. The solid black curve shows a theoretical relationship between rate of thermal injury accumulation and temperature. The solid blue line shows a theoretical homeostatic capacity rate under control conditions. When the temperature is below a critical temperature, *T_c_* (indicated by the vertical blue arrow), the homeostatic capacity exceeds the injury accumulation rate, and the animal can maintain cellular homeostasis. At temperatures above *T_c_*, the rate of injury accumulation is higher than the homeostatic capacity rate, causing cellular damage to build up, followed by mortality (ΔLoss of homeostasis, the shaded area). In theory, exposure to a toxicant would decrease the homeostatic capacity rate since handling the toxicant leaves less capacity to repair damage from thermal stress (shown as the dashed orange line). Accordingly, *T_c_* will be shifted to a lower temperature upon exposure to a toxicant (the animal becomes more susceptible to thermal stress). The figure and its concept is adapted from Wehrli et al. (2025) ^28^.

Our goals for this study were twofold. First, we aimed to determine whether the springtail *Folsomia candida* (a common soil arthropod) becomes more sensitive to temperature extremes, or heatwaves, when exposed to a field-realistic pesticide residue mixture formulated at regulation-compliant, predicted environmental concentrations (PEC; supplementary Table S1, see Methods). We used static (constant-temperature) and dynamic TDT experiments under ramping and daily fluctuating temperature regimes to quantify any shift in thermal sensitivity and critical temperature (*T_c_*). Second, we used ERA5-Land soil temperature reanalysis data for Europe from 1950 to 2026 to estimate the land area over which regulation-compliant pesticide application would be expected to increase thermally induced mortality of springtails, relative to pesticide-free soils.

## Materials and Methods

### Test Animals

*Folsomia candida* (Isotomidae, Collembola, “Berlin Strain”) cultured in Petri dishes with a base of moistened plaster of Paris/active charcoal (8:1 w:w). Cultures were kept at a constant 20 ± 1°C (12:12 light/darkness cycle) while being fed *ad libitum* with dried Baker’s yeast. For all experiments, we used adult animals of similar size randomly collected from mass cultures.

### Selection of pesticides and concentrations

Five formulated pesticide products were selected to represent a chemically diverse mixture reflecting realistic co-application patterns in agriculture: two herbicides (Cargon^®^ S: clomazone, Sugaro^®^ Gold: metamitron), two fungicides (Slick^®^: difenoconazole, Maxim^®^ 100 FS: fludioxonil), and one insecticide (Pirimor^®^: pirimicarb). Selection was based on their high detection frequency in Swiss agricultural soils ^29^ and the availability of established toxicity data for *F. candida*. These compounds have distinct modes of action against their respective target organisms (plants, fungi, insects), representing chemical diversity independent of any shared or divergent mechanism in non-target soil arthropods.

We applied formulated commercial products rather than pure active substances to reflect real-world exposure scenarios, where formulated products are applied directly to soils and co-formulants (e.g., petroleum naphtha, toluene, benzoisothiazole). This approach provides a more realistic worst-case exposure context than testing isolated active substances which may be less bioavailable in their pure form. However, all mixture predictions and statistical analysis were based on nominal active-substance concentrations alone, consistent with standard regulatory practice where co-formulant identities and ecotoxicity data are rarely available.

We tested three concentration scenarios: individual active substances at their established reproductive EC_10_ values from single-substance tests ^30^ to assess whether individual pesticide residues amplify thermal sensitivity and shift critical thermal limits; an equitoxic mixture (EC_10_-based) derived from the reproductive EC_10_ values of all five substances in fixed-ratio combination; and a predicted environmental concentration mixture (PEC-based) incorporating PECs taken directly from registration dossiers. The equitoxic ratio quantifies the relative toxicological contribution of each substance; the PEC-based ratio reflects environmentally predicted residue concentrations. This dual-mixture approach — one toxicologically equivalent, one environmentally realistic — enables assessment of whether thermal stress amplifies pesticide lethality across both regulatory and equitoxic exposure scenarios, and whether hazard scales consistently with environmental relevance or toxicological potency.

### Preparation of Pesticide-contaminated Soil

LUFA 2.2, standard sandy loam soil was obtained from LUFA Speyer (Speyer, Germany), for the exposure. The soil was spiked with different concentrations of the pesticide formulations, as described in Wehrli et al. 2026 ^30^. Reproductive EC_10_ concentrations were selected for the single substances and the EC_10_ mixture; Predicted Environmental Concentrations (PECs) were used for the PEC mixture (supplementary Table S1-3). Spiking was performed by mixing the calculated concentrations of the formulation stock solutions with demineralized water, then adding the spiking solution to the calculated amount of soil and vigorously mixing. Soil moisture was optimal at 24% ± 0.3% on a dry soil mass basis (equivalent to a soil water potential of ca. -5 kPa). Soil portions of 5 g ± 0.2 g were then added to glass beakers (Height: 49 mm, Diameter: 43mm; round honey jars, Beekeepershop.com). Soil properties were validated for moisture content after drying at 105 °C. The soil pH was measured according to OECD 10390 Soil Quality, determined with 1M KCl (pH-KCl). Soil concentrations are reported as measured mean concentrations of pesticides at the start and end of the exposure.

### Pre-exposure to pesticides

Organisms were exposed to pesticides via soil by adding 15 adult springtails (Fig. 2), collected at random from mass cultures using an aspirator, to each glass jar. In total 20 jars per pesticide treatment and temperature were prepared. The jars were then placed in a 20 ± 1 °C climate room for 48 h to reach internal steady-state concentrations of the pesticides ^30^ and acclimatize to the soil. Steady state (*t_ss,99_*) is reached in collembolans at 20 degrees for these pesticides after *t_ss,99_* <0.9d ^30^. Additionally, internal concentrations were assessed for all treatments by destructively sampling 3 jars of 40 adults each on day 2, at the end of the preexposure, to confirm pesticide load in the organisms (Supplementary Text S2, figs. S3 and S4). This was done by sorting the soil, transferring the adults to 2ml centrifuge tubes, and shock-freezing them at -80°C for downstream LC-MS/MS analysis of parent compounds and metabolites (extraction and LC-MS/MS methods in Supporting Information, tables S4–S9). After this pre-exposure, jars with soil and springtails were subjected to different high temperature treatments.

**Fig. 2.**
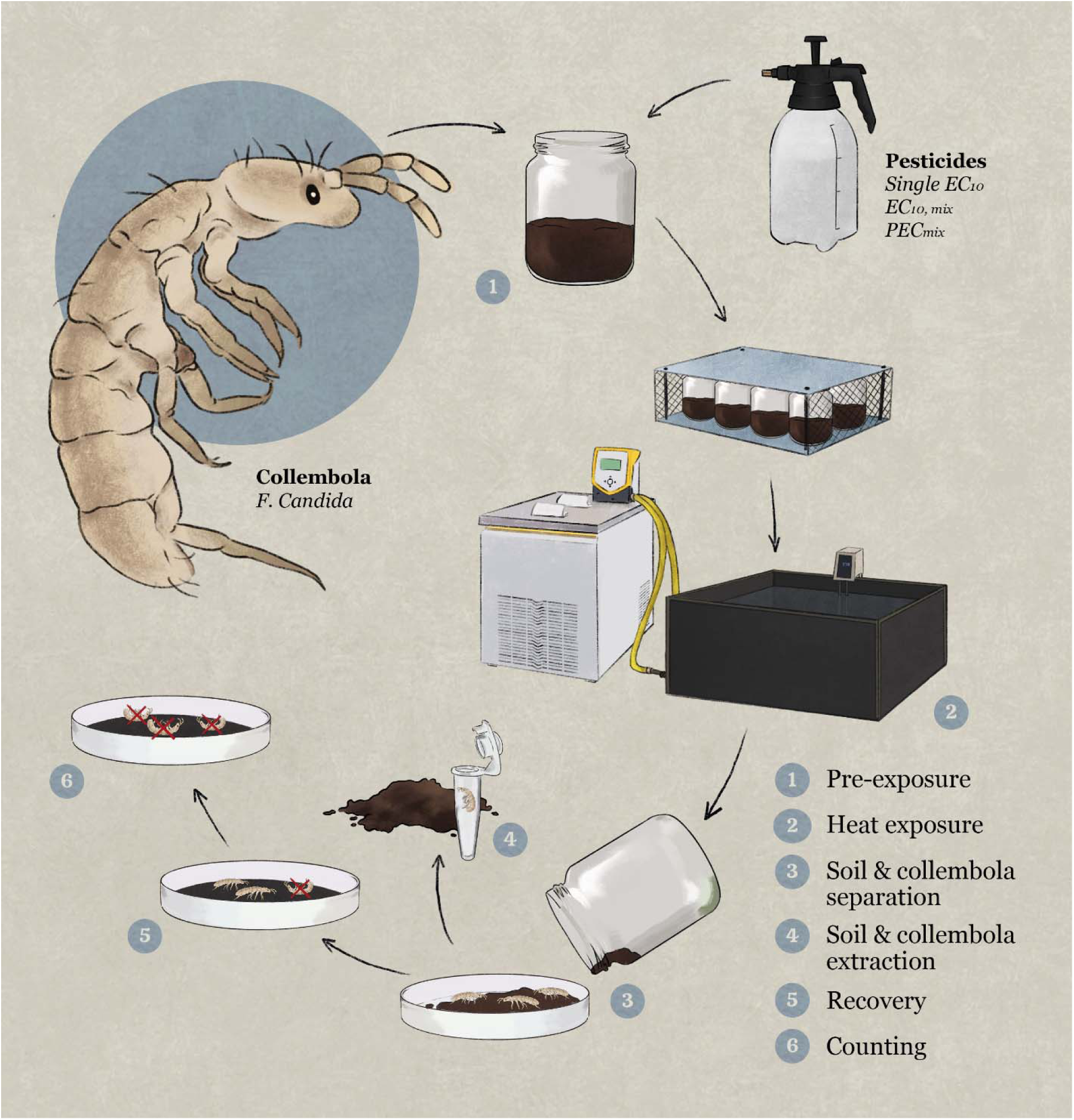
Graphical Overview of the Experimental Design. Graphical overview of the experimental workflow, from 48h pre-exposure in pesticide-spiked soil (1) and heat exposure in thermostatted water baths (2) through soil–animal separation (3) and extraction for LC-MS/MS analysis (4) to recovery (5) and counting (6). Details are given in Materials and Methods.

### Static TDT assays

The TDT assays were conducted to generate static TDT relationships (Fig. 2), in which springtails were exposed to increasing durations, yielding dose-response curves (Survival vs. exposure time) for each exposure temperature and pesticide treatment. This was done to estimate Lethal time (Lt_50_), defined as the time at which 50% of the exposed animals were dead, which indicates the dose of thermal stress.

The static assays were performed at temperatures ranging from 31.5 to 37°C (31.5, 32.5, 33, 34, 35, 36 and37 ± 0.2 °C). Four plastic boxes, each equipped with a Heater (Lauda Eco Gold, HETO waterbath Denmark, 2x Julabo corio c), were used for the water bath setup. To secure the jars during exposure, racks were constructed from galvanized metal plates and rods, each accommodating 10 jars. Each water bath contained four treatments, holding approximately 40 jars in total. Additional jars were placed in the water baths to maintain a sufficient water level for the heaters. Water bath temperature was measured using Tinytag data loggers equipped with PB-5001 thermistors (Tinytag, Chichester, UK). The temperature inside the soil in the glass jars was measured with a Grant Squirrel 1250 datalogger equipped with 0.1 mm copper constant thermocouples (Grant Instruments, Cambridge, UK). The target temperature inside the soil was reached in 4 min and, after removal, it reached non-stressing temperature (<28 °C) within 5 min. The chosen temperatures were within realistic extreme heatwave ranges of high summer soil temperatures experienced by soil arthropods globally ^31^. The glass jars prepared two days prior with steady-state and soil-acclimated springtails were removed from the climate room, briefly aerated, and then submerged in the static water baths. Sampling times were estimated based on previous work ^28,32^, ranging from max. 80 min for 37 °C to a maximum of 6000 min for 31.5 °C. These samplings were distributed to cover the full dose-response pattern for the specific temperature of the exposed organisms and to ensure a good fit for the chosen model. All treatments were sampled simultaneously, except for 2 samples for the control at 31.5 °C. The seven pesticide treatments and one control were sampled in duplicate; the organisms and soil from the glass jar were transferred onto a petri dish, where the soil was sorted for springtails. The springtails were then transferred to a small petri dish with a base of moist plaster of Paris. The organisms were scored as mobile or dead after 24h of recovery to assess true mortality (Lethality; LT_x_). An adult was considered alive when the organism walked normally in response to stimulation with a fine paintbrush. The remaining animals were scored as perished. As a control to assess potential confinement effects, we destructively sampled a 20°C control daily for 1 week and observed no mortality.

### Ramping TDT Assays

Ramped TDT assays were conducted with Thermostats (Lauda ECO RE 1050, Lauda, NJ, USA), equipped with a cooling system. The ramps were profiled to follow two different patterns, one dynamic ramp from 22 to 33°C in 27 hr, one ramp that simulated diurnal patterns (6h at 22°C, 6h to 31.5 (2x) or 32.5 (3x), steady for 6h at target high temperature, ramp down in 6h to 22°C then keeping at 22°C for 6h). Sampling was done according to a preplanned scheme, which was modeled with the TDT predictions according to Ørsted et al 2022 ^20^, to cover the decrease in survival.

## Data Analysis

Data analysis was conducted in RStudio with R version 4.4.2, using the packages tidyverse, readxl, drc, car, cowplot, RColorBrewer, purrr, segmented, deSolve, patchwork, and emmeans for data analysis sections.

Raw data was imported from a clean Excel sheet where we calculated the following biological endpoint: survival (Eq. 1).

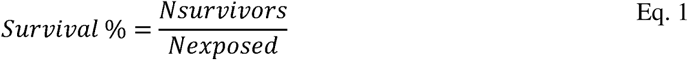

### Dose response modeling for mortality (Lt_x_)

For each Treatment × Temperature × Experiment combination, survival-fraction data (proportion of individuals alive at each time point) were fitted with two-parameter dose-response models (drc package), with the upper asymptote fixed at 1 and the lower asymptote fixed at 0. Four candidate model families, log-logistic Eq.3 (LL.2), log-normal Eq.4 (LN.2), Weibull type 1 Eq.5 (W1.2), and Weibull type 2 Eq. 6 (W2.2), were compared per curve by corrected Akaike Information Criterion Eq.2 (AICc). Corrected Akaike Information Criterion (AICc), where k is the number of estimated parameters and n the number of observations. The model with the lowest AICc was selected

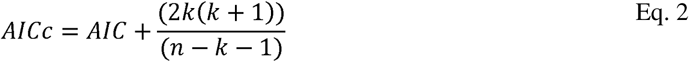

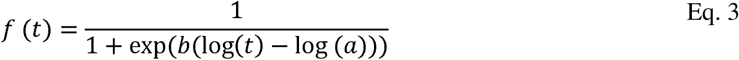

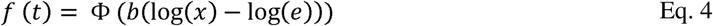

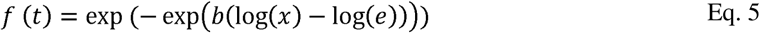

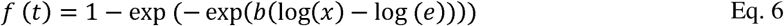

Across all 51 fitted curves, only two families were ever selected as best fit: Weibull type 1 (48 curves) and log-logistic (3 curves). Lt_50_ (the exposure time at which 50% mortality is predicted) was extracted from each winning model with delta-method 95% confidence intervals (fitted curves in fig. S5).

Per-treatment thermal death time (TDT) regressions were fitted by ordinary least squares Eq.7, where T is temperature (°C), a is the intercept, and b is the slope. The thermal sensitivity parameter z =-1/b represents the temperature increase (°C) required to reduce Lt_50_ by one order of magnitude. Segmented (piecewise-linear) regression was applied to each treatment’s TDT curve. The Davies test assessed whether the breakpoint was statistically significant (p < 0.05).

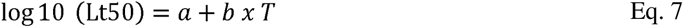

Statistical comparisons of treatment and temperature effects on Lt_50_ were performed using Type-II ANCOVA (log_10_(Lt_50_) ∼ Temperature + Treatment). The reduced model (interaction removed) was retained when the Treatment × Temperature interaction was non-significant (p > 0.05). Control contrasts were obtained through Dunnett’s contrasts (emmeans) applied to the final reduced model.

### Ramp data analysis with GLM

Two ramp experiments were carried out: a graduated ramp (a monotonic temperature increase from 22 to 33 °C over 27h) and a cyclic ramp (five repeated heating cycles between 22 and 31.5 and 32.5 °C over 4.5 days, simulating a multi-day heatwave). Temperature profiles were recorded by dataloggers in the experimental water baths (four loggers per experiment, averaged). For each ramp, a quasibinomial GLM (survival ∼ Treatment × target temperature [graduated ramp] or Treatment × time [cyclic ramp], logit link) was fitted to the observed survival counts to test the Treatment × temperature/time interaction via F-tests on the deviance (Type I and Type II; the quasibinomial family precludes likelihood-ratio tests due to the estimated dispersion parameter). Threshold temperatures (T99, T95, T50 where fitted survival drops to 99%, 95%, and 50%) were obtained by inversion of the GLM with delta-method confidence intervals.

### Mangold-Döring 2023 temperature damage–repair–hazard model

This analysis used a new parameterization of a toxicokinetic–toxicodynamic (TK-TD) damage–repair–hazard model (structure in fig. S1) applied to thermal death time (TDT) data for the springtail *Folsomia candida* under control and pesticide-exposure conditions. The governing differential equations are identical to those of the source model of Mangold-Döring et al. (2023) ^33^. The exact parametrization can be found in supplementary text S1 where we re-state the source model and the empirical input used here, how to derive each parameter and give specifics about the numerical solution method used in the analysis. Supplementary Table S11 gives the final parameter values used in this analysis. Finally, supplementary Table S10 summarizes, parameter by parameter, the correspondence between the source estimation procedure and the TDT adaptation.

### Spatially explicit thermal-mortality risk mapping (Europe, 1950–2026)

The calibrated MD model was applied across continental Europe to quantify the spatial extent of heat-driven mortality risk and the additional risk attributable to pesticide exposure. The model was driven by ERA5-Land hourly soil temperature (variable stl1, soil temperature level 1; ^34^) on its native 0.1 × 0.1° grid (approximately 11 km), for the month of July of every year from 1950 to 2026 (n = 77 years) (workflow in fig. S2). July was selected as the climatological month of peak soil temperature across the study domain.

### Study domain

The analysis domain was restricted to geographic Europe rather than to the ERA5-Land request box (12 °W to 40 °E, 35 to 72 °N). The southern boundary was defined by linear interpolation in longitude between twelve vertices (longitude °E, latitude °N): (−12, 35), (−6, 35), (−5, 36), (0, 36), (5, 36.5), (9, 36.5), (12, 36), (16, 34.5), (20, 34.5), (24, 34.5), (28, 35), (40, 35). The boundary therefore lies at 35 °N at the western and eastern ends, rises to 36.5 °N over the western Mediterranean, and dips to 34.5 °N between 16 °E and 24 °E, so that southern European islands are retained. Four longitude-banded latitude cut-offs (below 36.0 °N west of 1 °W; below 37.2 °N from 1 °W to 7.4 °E; below 37.6 °N from 7.4 °E to 11.8 °E; below 34.6 °N east of 11.8 °E) additionally removed the mainland slivers of Morocco, Algeria and Tunisia admitted by the latitude envelope. These cut-offs were applied only to cells classified as land, using the global-land-mask package ^35^, so that Mediterranean islands and coastal cells were retained. Water cells erroneously classified as land by ERA5-Land (for example the Sea of Azov, shallow inland water bodies and coastal lagoons) were removed by the same land mask.

### Model integration

For each grid cell, treatment (Control, PEC_mix_) and year, the MD ODE system was integrated over the complete July hourly temperature trajectory using identical parameters to those validated in the laboratory ramp experiments: Control (b = −0.3374, a = 13.806, *T_c_* = 31.80 °C) and PEC_mix_ (*b* = −0.3136, *a* = 12.893, *T_c_* = 30.29 °C), with α, *kT*, *hbg* and *bT* derived as described above. Initial conditions were *D(0) = 1* (at the damage threshold), *H(0) = 0* (no accumulated hazard) and *S(0) = 1* (full survival).

The reference backend solved the system per cell with the LSODA adaptive solver (SciPy ^36^; relative tolerance 10^−6^, absolute tolerance 10^−8^, maximum step size 1 h). The solution was evaluated on a uniform grid of 96 points per day, from which DET was obtained by midpoint quadrature. A GPU-accelerated fixed-step fourth-order Runge–Kutta backend, integrating on the native hourly forcing grid, was used for production runs over the full 77-year record. Agreement between the two backends was verified on 200 randomly selected grid cells with complete hourly data in the first year of the record, on which the maximum absolute difference in final survival fraction was below 10^−3^.

### Three per-cell endpoints were retained from each integration

(i) Expected mortality: 1 − S(t_end), the final survival deficit at the end of July.
(ii) Damage-exposure time (DET): the time-integral of supra-threshold damage, DET = ∫ max(0, D(t) − 1) dt, in units of damage-days (dimensionless damage integrated over time). DET captures both the magnitude and the duration of thermal damage above the no-damage threshold as a single continuous metric, rather than counting threshold-crossing days.
(iii) Maximum temperature T_max_: the peak hourly soil temperature reached in July.

### Extrapolation control and valid-cell definition

ERA5-Land returns soil temperatures up to 45–59 °C in some cells during the hottest years, far exceeding the TDT calibration range (maximum 37 °C). The exponential damage term exp(α(T − Tc)) grows without bound at these temperatures and produces non-physical DET values. In each year, a cell therefore entered the aggregates only if the integration returned finite survival for both treatments and the cell’s July maximum temperature was finite and at or below 38 °C, 1 °C above the calibration upper bound (“paired model support”). The 38 °C limit was chosen as the most conservative bound at which the pesticide-attributable gap (PEC mix minus Control) remained positive in all 77 years. The valid cell set varies between years but is identical for Control and PEC mix within a year, so that the pesticide-attributable difference is always a like-for-like comparison; the total valid area is reported for every year and ranged from 5.94 to 7.21 million km^2^. Rather than rendering the excluded cells as “no data” — which would misleadingly appear as zero damage across southern Iberia and Anatolia — every land cell whose July maximum exceeded 38 °C in more than half of the years with valid temperature data is drawn in the maps as a separate categorical class (“outside model analysis range”, grey with hatching). Exclusion from the aggregates is applied per year, so such a cell still contributes in any year in which its own July maximum remained at or below 38 °C. Area-weighted July T_max_ was averaged over the same paired-support mask as the excess-DET series, not over the unrestricted land area. Averaging over all land instead mixes in cells above the model’s 38 °C validity limit, disproportionately so in hot years, which inflates the apparent warming trend.

### Difference maps of projected heatwave lethality of springtails

Difference maps are shown in two versions. The unmasked version (Fig. 8A, fig. S9A) includes all cells with paired model support in at least one year and shows the mean of the annual PEC-mix-minus-Control difference in DET. A second, masked version (Fig. 8B, fig. S9B) additionally excludes cells where Control alone — that is, heat without pesticide exposure — already causes an expected mortality at or above the displayed threshold, averaged across the years in which the cell was valid, so that pre-existing heat mortality in these already-critical cells is not visually attributed to the pesticide effect. This masking is applied only for map display and does not affect the land-at-risk areas or the trend statistics reported below.

### Land-at-risk estimation

“Land at risk” was computed independently for each year as the total area of paired-support cells whose expected July mortality equalled or exceeded a given threshold, evaluated separately for Control and PEC mix. Thresholds of 25% and 50% were computed; 25% was used for the primary comparison (Fig. 8D) and 50% is shown in fig. S9D. Cell areas were derived from coordinate-midpoint cell edges by spherical geometry on a sphere of radius 6371 km. The pesticide-attributable signal was quantified as the difference in total land-at-risk area between PEC mix and Control (the “gap”), and as the per-cell difference in DET (the difference maps). Two summaries of the gap are reported: its value in a given year, and the arithmetic mean of the 77 annual values (the “climatological gap”).

### Temporal trends in land at risk

Annual values of mean excess DET, area-weighted July T_max_, and land-at-risk area for each treatment and for the PEC-minus-Control gap were regressed against year by ordinary least squares (n = 77 years), with slopes reported per decade together with 95% confidence intervals and R^2^. Because the annual series are temporally autocorrelated, significance is additionally reported from heteroskedasticity- and autocorrelation-consistent (Newey–West) standard errors at a fixed lag of 2, and from two distribution-free alternatives: the Theil–Sen slope with its 95% confidence interval, and the Mann–Kendall rank correlation. Land-at-risk area was defined per year using the same expected-mortality thresholds as above; the Control-mortality criterion used for map masking is a separate, display-only filter and does not enter these regressions. All values are given in supplementary table S15.

## Results & Discussion

### Exposure to pesticides shifts *T_c_* to lower temperatures

We exposed springtails via soil to five representative single formulated pesticides in concentrations equivalent to the reproductive EC_10_, as well as to an equitoxic EC_10, Mix_ and a PEC_soil_ mixture of these five pesticides. These five substances (two fungicides, two herbicides and an insecticide) are among the most abundant and toxic pesticides found in Swiss soils; ^29,30^. The toxicities of both mixture ratios have been characterized previously (supplementary table S2; ^30^). Only mixture results are discussed here in detail; the results for the single substances can be found in SI (Supplementary fig. S6). Animals were exposed for two days prior to static thermal assays, performed with animals remaining in the soil during the whole experiment (see methods and Fig. 2). Body concentrations of the focus pesticides had reached steady state within the pre-exposure duration (time to steady state <0.9 days; ^30^). Importantly, the soil concentrations of the chosen PEC pesticide mixture were at least 37 to 697-fold lower than concentrations causing detectable sub-lethal effects to our model species ^30^ (Fig. 3). Internal concentrations of springtails exposed to PEC_mix_ were 31 to 284-fold lower than concentrations in the single-substance exposure, corresponding to the reproductive EC_10_ ^30^.

**Fig. 3.**
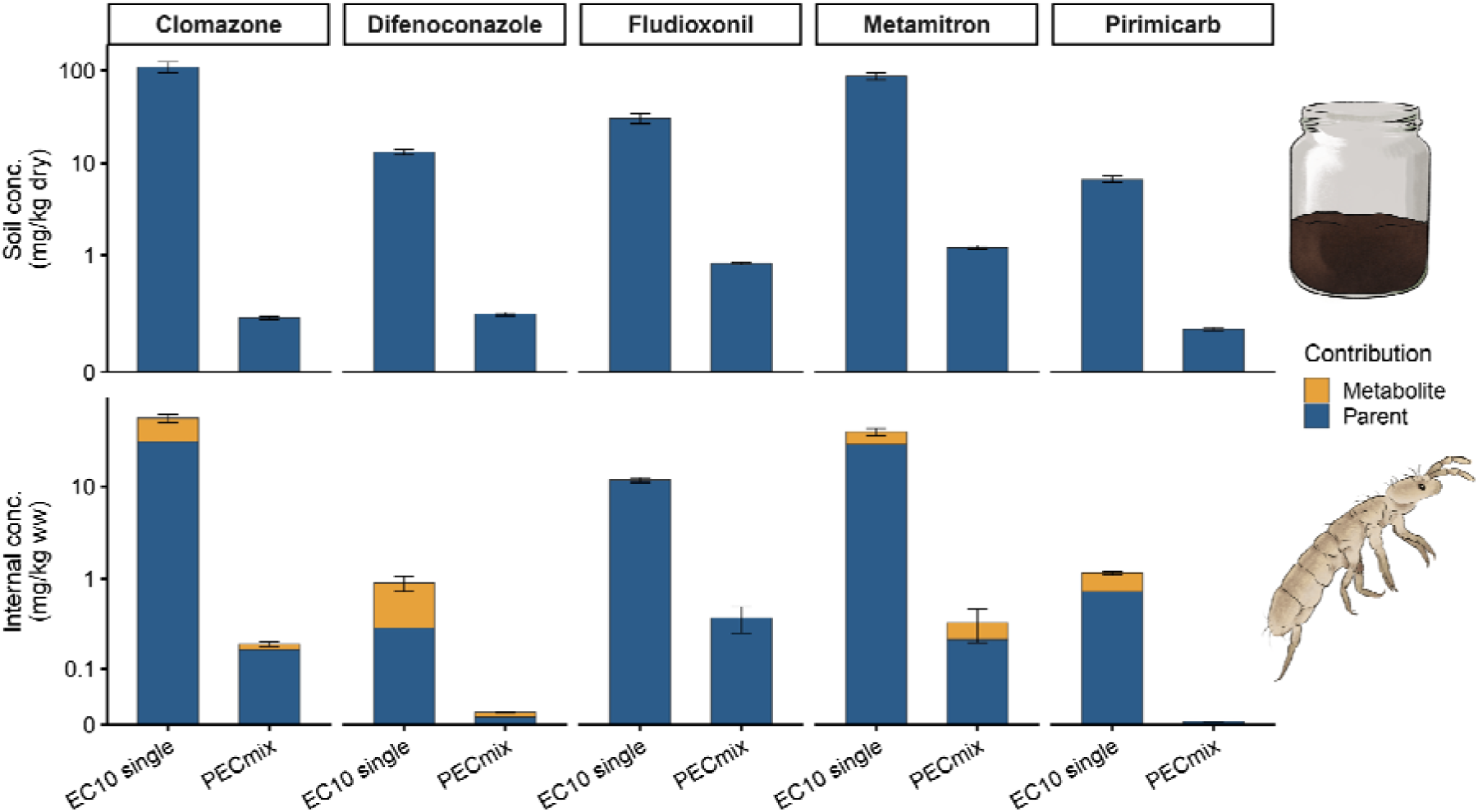
Field-realistic pesticide mixture (static PEC_mix_) resulted in soil and internal concentrations one to three orders of magnitude lower than single-substance EC_10_ exposure (static single). Measured soil concentration (top row, mg kg ^-1^ _dry soil_) and internal concentration (bottom row, mg kg ^-1^ _wet weight_; stacked by parent compound (dark blue) and metabolite contribution (orange)) are shown for each of the five test substances (Clomazone, Difenoconazole, Fludioxonil, Metamitron, Pirimicarb) following two days of pre-exposure at 20°C. Bars show mean ± SE (soil: n = 6; internal: n=3, with parent and metabolite summed per replicate before averaging). The y axis is on a log-scale, since these values are one to three orders of magnitude lower than the Static Single bars and would otherwise be indistinguishable from zero on the shared axis.

Exposure times causing 50% lethality (Lt_50_) at a given constant temperature were plotted against temperature and subjected to piecewise regression (Fig. 4). Control animals showed a change in slope near 32.6 °C [95% CI 32.07, 33.12], whereas in pesticide-treated soil no breakpoint was resolvable within the tested range, consistent with a lower *T_c_*. At 31.5 °C, control animals reached a median lethal time of 3,264 min (≈ 54 h) versus 1,310 min in PEC_mix_-exposed animals (non-overlapping 95% CIs), a reduction to 40% of the control value. Because the PEC_mix_ soil concentrations lie 37- to 561-fold below concentrations causing detectable sub-lethal effects in this species ^37^, this constitutes a synergistic interaction between pesticide exposure and high temperature ^20,28^. The effect was confined to this near-threshold region: at 32.5–36 °C, where both treatments lie above their respective *T_c_* thresholds, Lt_50_ values converged (ratios 0.9–1.3, overlapping CIs), as a downward shift in *T_c_* predicts and as previously reported for other toxicants in this species ^28^. The equivalent Arrhenius plot (Fig. 4; inset) shows a clear shift in reaction rate constants behind the injury accumulation between 31.5 and 32.5 °C, indicating a transition from the permissive to stressful temperature range for control animals. In the pesticide-exposed animals no such transition was observed, indicating that the pesticides shifted the upper boundary of the permissive temperature range downwards, in accordance with our hypothesis ^20,28^. The same qualitative difference from control was observed for each of the single pesticides applied in sub-lethal concentrations (Supplementary fig. S6).

**Fig. 4.**
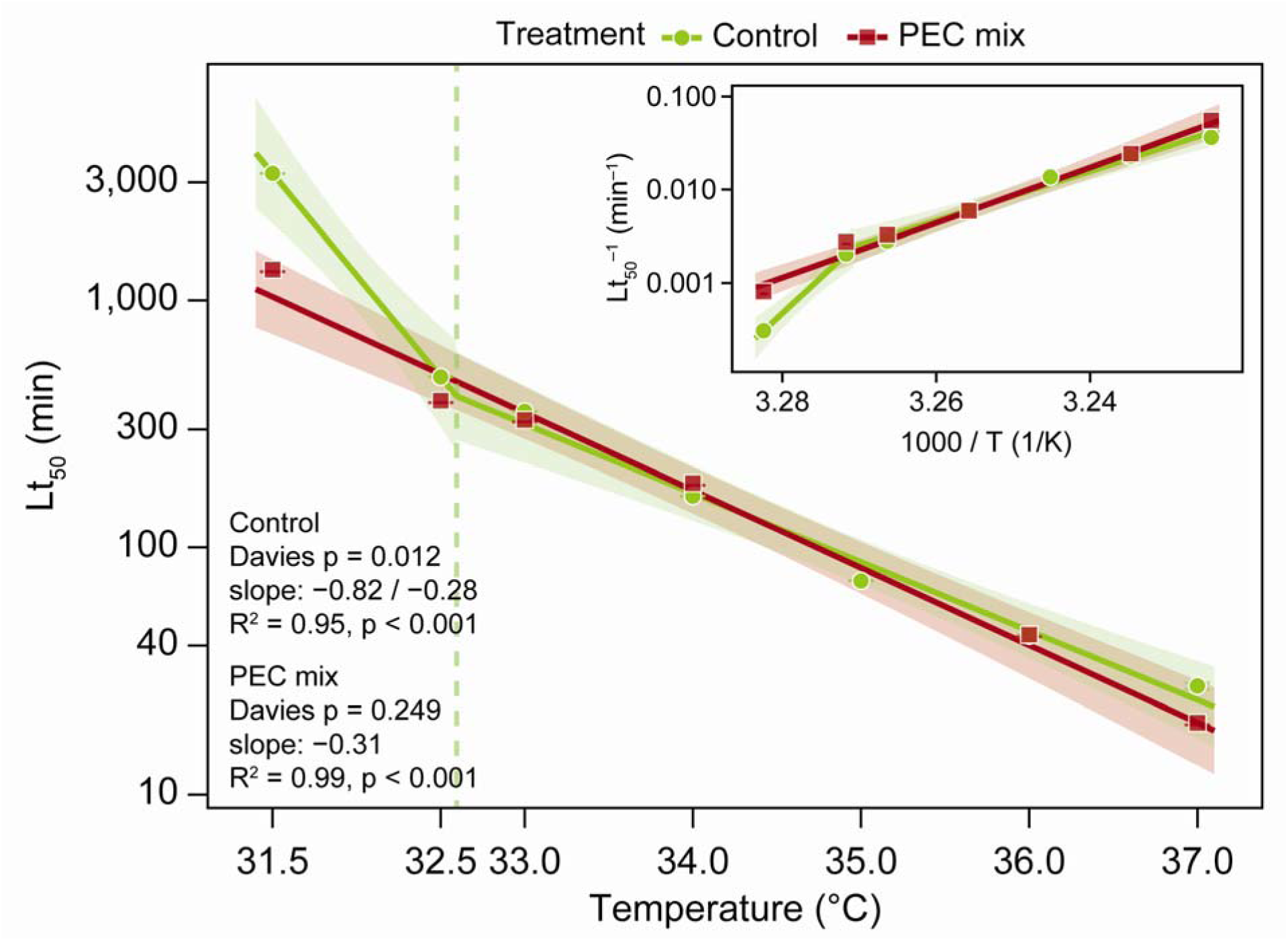
Under constant temperatures, pesticide exposure shifts *T_c_* for the PECmix-exposed animals. Relationships between thermal tolerance of springtails measured as exposure time to reach 50% lethality (Lt50); temperature for controls (green dots) and animals exposed to PECmix (red squares). Data are shown as median Lt_50_ ± SE on a log scale. Segmented (Davies-test) regression identified a steep mild-stress segment and a shallow acute-stress segment in the control (breakpoint 32.60 °C) [32.07, 33.12]). In the PEC_mix_ treatment, the test failed to reject the linearity assumption (Davies p > 0.25). Inserts show Arrhenius plots for the rate of injury accumulation describing the inverse of Lt_50_.

### Dynamic thermal exposure shows a pesticide-induced lowering of *T_c_* by 1.5 °C

Using the same exposure system as described above, we next tested thermal tolerance of springtails in a ramping experiment using a slow, gradual temperature increase allowing springtails to acclimate physiologically to warm conditions during the ramp ^38,39^. Here, the lethality of pesticide-exposed springtails started when the temperature reached ca. 30.3 °C, whereas in control animals it began at ca. 31.8 °C (Fig. 5). Throughout the experiment, pesticide exposure resulted in considerably lower survival compared to control. Using the Mangold-Döring (MD) damage–repair model ^33^, parameterized from the slopes of static TDT regressions (Fig. 4) and from observed values of *T_c_* in the gradually increasing temperature setting (Fig. 5), we observed, compared and modeled dynamic survival trajectory and found good prediction with a slope of 0.99 (Supplementary fig. S7 and tables S12 and 13).

**Fig. 5.**
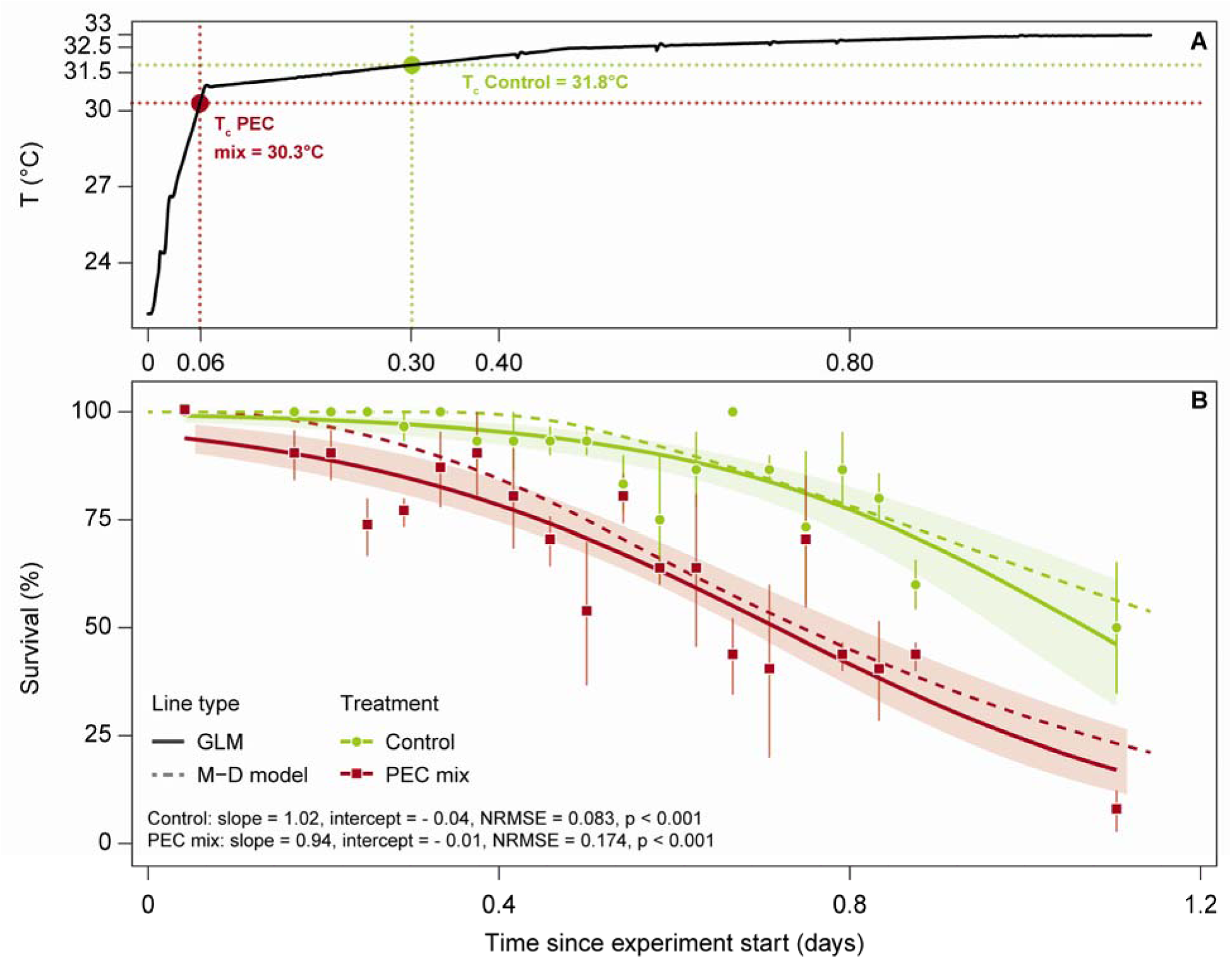
Under a graduated temperature ramp, PEC_mix_-exposed springtails cross the 99% survival threshold 1.5 °C earlier than controls. Relationships between thermal tolerance of springtails measured as exposure time to reach 50% lethality (Lt_50_), temperature for controls (green dots) and animals exposed to PEC_mix_ (red squares). For springtails exposed to a graduated 22 to 33 °C ramp over 27 h (Fig. 5A), the Treatment × Temperature interaction was significant (F = 5.01, p = 0.027). The PEC_mix_ survival trajectory (Fig. 5B) had already detached from control by the second timepoint, when the temperature was ∼ 31 °C, and remained below it throughout the experiment. *T_c_* was defined at the point where the fitted survival first falls below 99% (supplementary table S12). The PEC_mix_ treated animals crossed this threshold 1.51 °C before the control animals (T_99_ = 30.29 °C for PEC-mix vs 31.80 for control). The difference narrowed monotonically as the threshold dropped (T_95_ −1.11 °C; T50 −0.40 °C). The MD damage–repair model ^33^, parameterized from the static TDT regressions and the derived *T_c_* based on the T_99_, reproduced the observed dynamic survival trajectory with an NRMSE of 0.08 for the control and 0.17 for the PEC_mix_ on the obs-vs-pred axis (Supplementary fig. S7 and table S13).

In a third experiment, we subjected springtails to diurnal thermal fluctuations (DTF) simulating temperature conditions in a field setting, shifting between daytime high-temperature extremes and night-time benign temperature. Here, we again found that pesticide-exposed animals had lower survival than controls throughout the experiment (Fig. 6), indicating a reduction in *T_c_* and a narrowing of the permissive temperature range. The MD damage–repair model (Fig. 5 and 6), calibrated against data shown in Fig. 5, captured the observed pattern of survival decline in Fig. 6 relatively well ^40^, although there are slight discrepancies that might be due to the uncertainties of acclimation and unknown repair processes that are not covered in the MD model (Supplementary fig. S7 and table S13). Taken together, the MD model’s performance in both experiments was consistent with the EFSA guidelines for TKTD model evaluation, with NRMSE below 0.18, well within the EFSA-recommended threshold of ≤0.5, and a qualitative match to the observed response pattern consistent with EFSA’s complementary qualitative evaluation criterion ^41^. The MD model indicated that survival of pesticide-exposed animals continued to fall and was further from survival of controls as time and the number of DTFs reached stressful temperatures (Fig. 6).

**Fig. 6.**
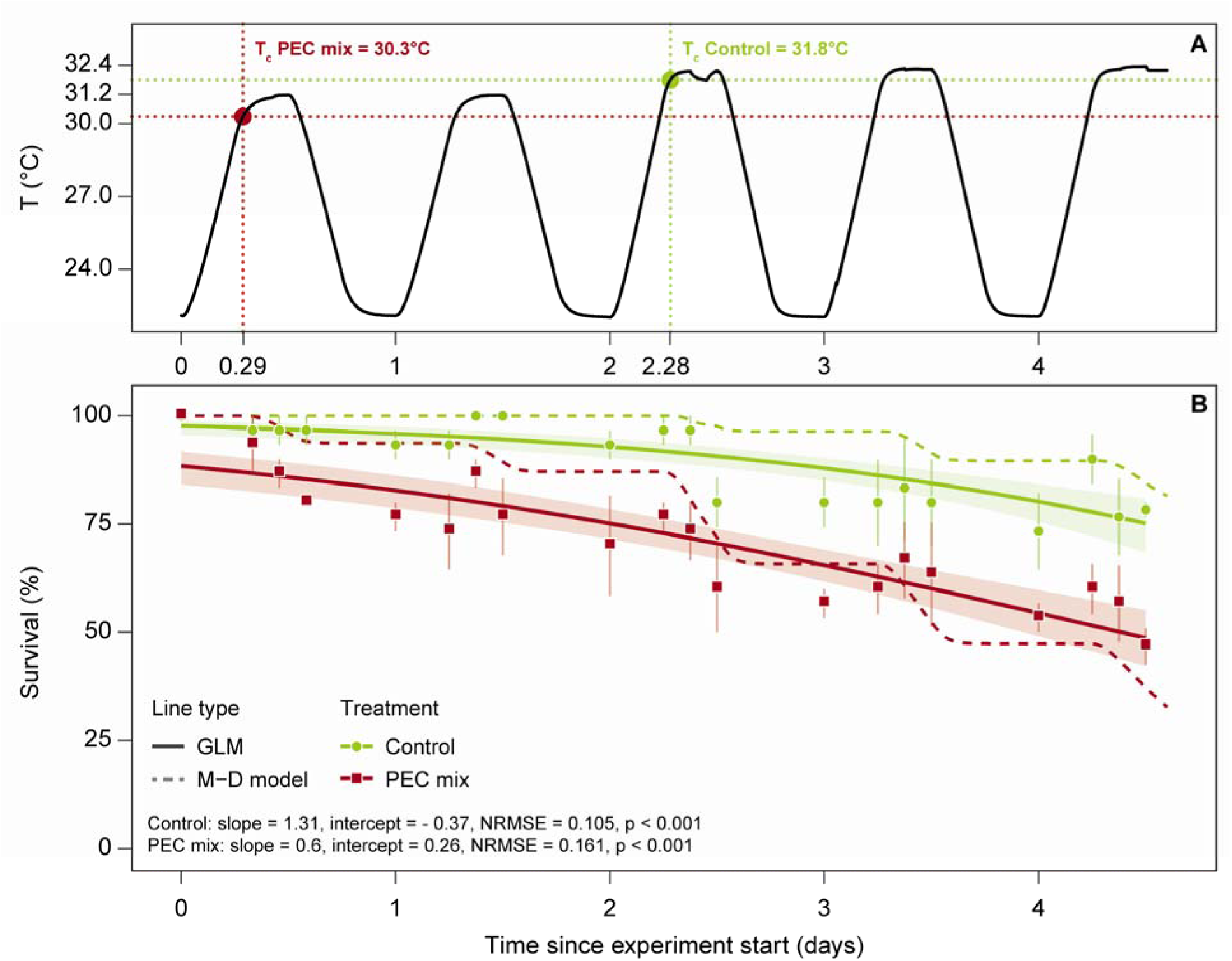
Under repeated daily heat cycles, PEC_mix_-exposed springtails sustain a 4.4–5.5-fold rise in the odds of mortality across a simulated 4.5-day heatwave. Springtails were exposed to five consecutive 24-h cycles spanning 22 to 31–32.3 °C peaks (A), with destructive sampling at 20 time points across 4.5 days ((B); n = 3×10 individuals per Treatment × time point). The model tracked the data well, with an NRMSE of 0.1 and 0.16 for control and PEC_mix_ respectively. In the quasibinomial-GLM analysis, the Treatment effect was highly significant (F = 92.92, p = 1.2×10^-16^); the main Time effect was equally strong (F = 109.79, p = 1.1×10^-18^); the Treatment × time interaction was non-significant (F = 1.17, p = 0.28). PEC_mix_ loaded animals carried a sustained 4.4–5.5-fold rise in odds of mortality (OR) across the entire simulated 4.5-day heatwave (supplementary table S14): at no sampling point did the OR cross unity, and the lower 95 % bound never fell below 2.6. Final-cycle survival was 78 % in control, 47 % in PEC_mix_.

Synergistic interactions between effects of high temperature and pesticides have been documented in laboratory experiments with aquatic organisms before (see recent reviews in ^42,43^). However, no studies have provided and incorporated parameters describing the rate of thermal injury accumulation or the position of *T_c_*, which have been suggested by some authors as the proper hallmark of thermal tolerance ^44,45^. Therefore, this study builds on previous studies that provided statistical evidence of synergistic interactions by offering a mechanistic understanding that is crucial for modeling. Substantiated by all three of our experiments, the applied parameterized GUTS model gave credible predictions even for the DTF thermal regime where periodic returns to permissive temperatures could potentially induce improved thermal tolerance through physiological acclimation ^38^. Importantly, the results support our hypothesis that pesticide exposure reduces the homeostatic capacity rate and, accordingly, *T_c_*, which is the reason why thermal tolerance is affected (Fig. 1). In short: pesticide residues, without causing a direct effect at low field-realistic concentrations, hinder the repair of thermal injury.

It seems that the mode of action of the pesticide is largely irrelevant for thermal tolerance at PEC concentrations: There was no detectable difference in *T_c_* between the herbicides, fungicides and insecticides. The presence of a chemical body burden, which engages the same repair processes as thermal injury, depresses the rate of homeostatic recovery and increases thermal sensitivity in the test organisms. This mechanism is substantiated by data on other substances ^42,43^, as well as by additional experiments investigating single compounds individually, in different concentrations and in different mixture ratios, all leading to the same conclusion (Supplementary fig. S6).

### Generalization of Thermal Tolerance Loss in Ectotherms

We found evidence for the proposed mechanism of thermal tolerance loss across ectotherms of different trophic and taxonomic levels exposed to a range of contaminants (Fig. 7). In the aquatic compartment, mosquito larvae (n= 3), damselflies larvae (n = 21), and fish (n = 11) showed a mean loss of thermal tolerance of 1.8 ± 1.7 °C (Supplementary Table S16) ^46^. In the terrestrial compartment, where significantly less data is available, Collembola (n =10) and mosquito adults (n = 6) showed a mean loss of 1.7 ± 0.9 °C (Supplementary Table S17) ^28^. Pooling all 21 aquatic and terrestrial thermal tolerance estimates for organic pesticides (11 different studies), thermal tolerance loss averaged 1.7 ± 1.1 °C across both compartments (Supplementary Table S18); this is a transparent summary rather than a formal meta-analytic estimate, since it combines two different endpoints and different test protocols (*CT_max_* loss and *Lt_50_*-based shift). Moreover, most of the compiled literature studies tested concentrations above the EC_10_, often by orders of magnitude, yet report a comparable magnitude of *T_c_* compression to what we observe here at field-realistic, sub-EC_10_ concentrations — indicating this vulnerability is not confined to high-exposure scenarios and is relevant even at the low, regulation-compliant concentrations organisms actually encounter. These results indicate that our mechanism is potentially generalizable across ectotherms, further underscoring the relevance of considering chemical pollution in thermal tolerance assessments.

**Fig. 7.**
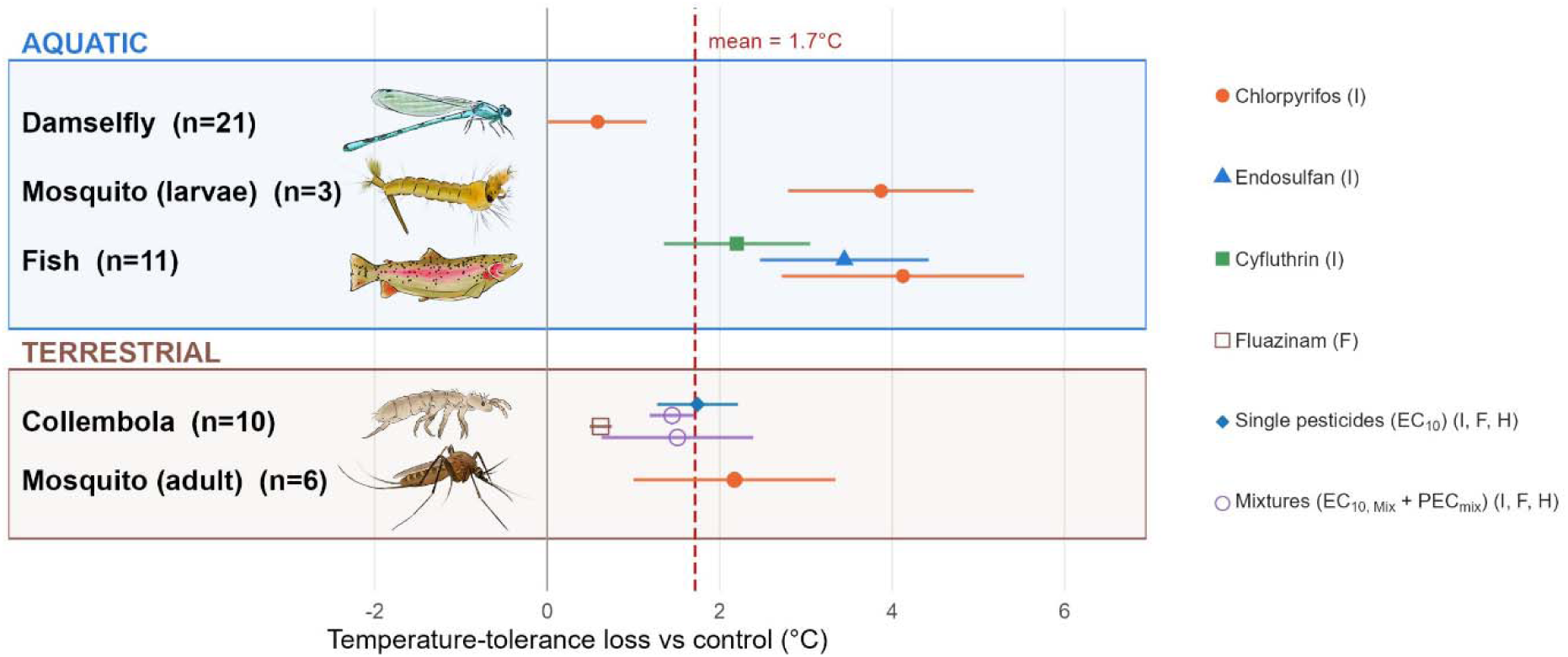
Chemical-induced loss of thermal tolerance generalizes across ectotherms. (A) Mean ± SD or 95% CI loss of heat tolerance relative to unexposed controls, compiled from ten published aquatic (chlorpyrifos, endosulfan, cyfluthrin; mosquito larvae, damselflies larvae, fish; critical thermal maximum (*CT_max_*)) ^46^ and terrestrial studies (chlorpyrifos, single/mixture pesticide formulations, fluazinam; *F. candida Lt_50_* and Mosquito adult *CT_max_*-based shift) ^28^. Dashed line: overall mean across all 21 individual studies/treatments (1.7 ± 1.1 °C; Supplementary table S16–S18 and Supplementary Text S3). Icons in brackets show the tested compound classes (I) Insecticide, (F) Fungicide and (H) Herbicide, single pesticides are pesticides formulations and their mixtures.

**Fig. 8.**
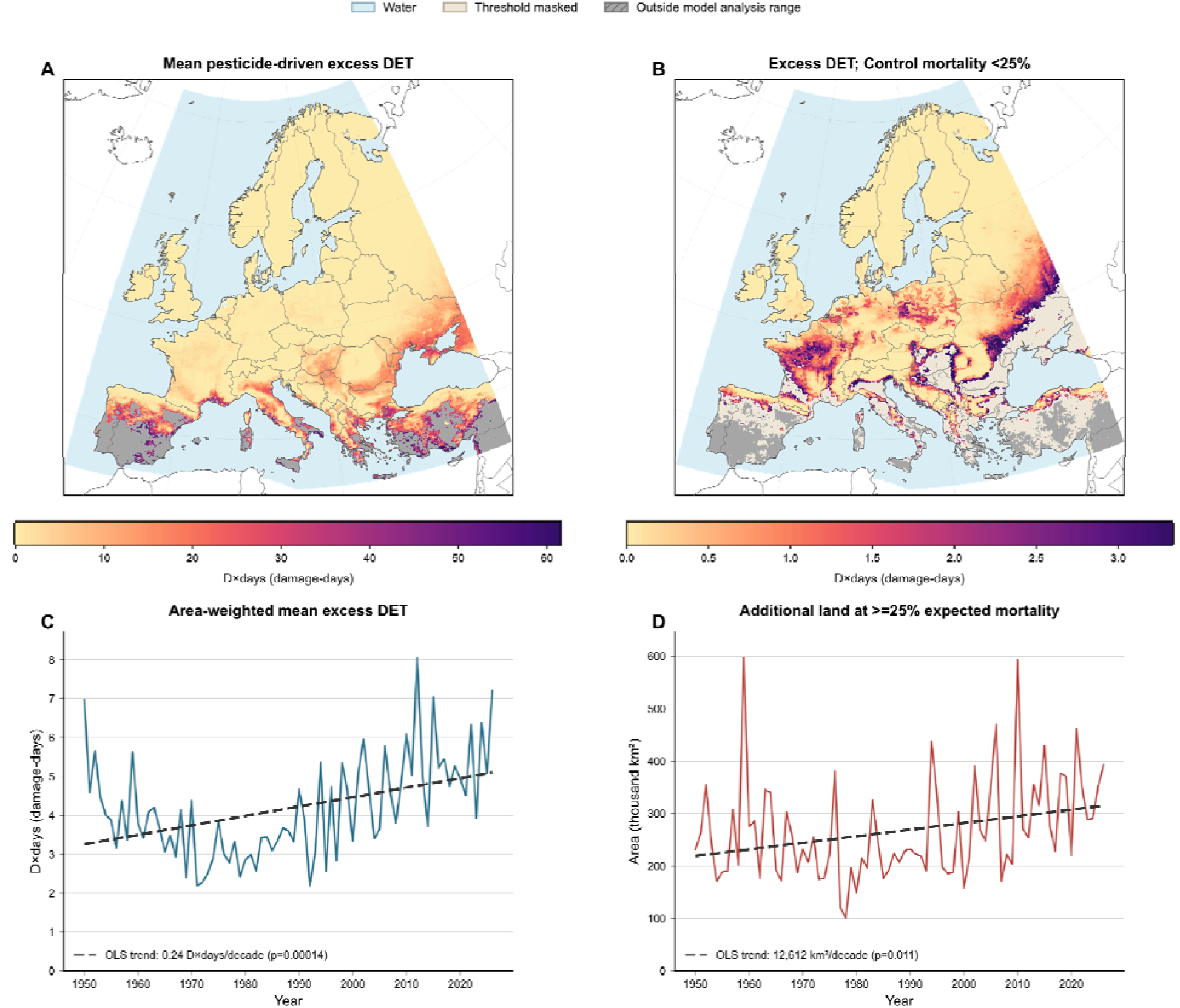
Pesticide contamination amplifies soil-organism heat mortality across Europe, 1950– 2026 (July, ERA5-Land, 0.1° grid). The MD damage–repair model, parameterized from the static TDT regressions, was applied to each land cell’s hourly soil-temperature history to derive expected mortality and damage-exposure time (DET). DET (D·days) is the time-integral of the model’s excess damage state above its no-damage threshold, capturing magnitude and persistence. (A) Mean pesticide-driven excess DET (PEC_mix_ minus control) over the 77-year record: all terrestrial cells. (B) The same, excluding cells where heat alone already causes ≥25% control mortality (beige), isolating where residues add damage rather than compounding already-lethal heat; this mask is for display only and enters no calculation. Note the separate color scales. Cells exceeding 38 °C July maximum in most years and thus falling beyond the calibrated TDT range, where the organism is heat-killed outright, are shown in grey with hatching. (C and D) Year-by-year gap across valid cells: excess DET (C) and additional land area crossing the 25%-mortality risk threshold (D), with ordinary-least-squares trends. The gap is present throughout the record and intensifies significantly (excess DET +0.24 D·days decade^-1^, p <0.001; additional land at risk +12,612 km^2^ decade^-1^, p = 0.01), against a background warming of +0.23 °C decade^-1^ (p < 0.001). See Supplementary fig. S9 (50% threshold) and table S15.

### Broad implications of pesticide-induced heat sensitivity in ectotherms

Using the MD modeling framework and ERA5-Land hourly soil temperature data (0-7 cm depth) from 1950 to the present, we mapped the mean annual excess damage days in July attributable to pesticide residues would increase thermal damage across the European continent using our proposed mechanism (Fig. 8A and fig S8). We depict this excess damage separately for the areas of Europe where high soil temperatures *per se* would theoretically cause less than 25% mortality (Fig. 8B). Results show that the presence of pesticides in soil has had an impact throughout the temperature measurement records since 1950 in vast areas of continental Europe. Pesticides added 4-5 extra D days (damage-days, the time-integral of excess thermal damage) during this peak month, during which heat-induced mortality could reduce populations of springtails (Fig. 8C). As this estimate is based on July alone, it is likely to represent a conservative lower end of the full-season pesticide-attributable damage, since substantial heatwave-driven damage may also occur in June and August. From 1950 to the present there has been a significant increase in the affected area, which is now ca. 0.39 million km^2^ in 2026, equivalent to 71% of the land area of France (Fig. 8D). This growing trend is expected to continue during the coming decades as the climate of Europe is predicted to become increasingly warm, with higher frequency and intensity of heatwaves ^1^.

Our prediction (Fig. 8) translates the laboratory-derived mechanism onto observed soil-temperature records to illustrate its potential spatial scale. It is a mechanistic projection of where the measured *T_c_* shift would matter, not a field measurement of pesticide impacts on soil fauna. Furthermore, our implicit model assumption, that the laboratory strain of *F. candida* is representative of populations distributed across Europe^47^, may not hold true in field observations due to local adaptations. Furthermore, behavioral avoidance of heat exposure by movement to deeper and cooler soil layers may play a role in reality but is not considered in our modeling framework. Both assumptions had to be made to produce experimental and modeling data, since these aspects currently have some data gaps. However, it is likely that heat tolerance is to some degree correlated with climatic conditions ^48,49^ and soil animals do evade stressful conditions by vertical movement in the soil profile - although this is constrained by the nature of the soil pore space ^50^. Despite the limitations of the model application with ERA5 soil temperature data, it is clear that the ecosystem services provided by soil animals, for example their importance for organic matter decomposition ^51^, are threatened by the synergistic interaction between high temperatures and pesticide concentrations much lower than regulatory cut-off levels, i.e., PECs.

### Environmental Implications

The central assumption underlying both chemical risk assessment and many climate-vulnerability models is that thermal limits are intrinsic organismal traits. Our findings challenge this view by showing that realistic chemical exposure can systematically reduce thermal tolerance through impaired repair of thermal injury. Consequently, environmental safety thresholds derived under benign temperatures may not remain protective under future climatic conditions. Because chemical pollution and climate warming increasingly co-occur across landscapes worldwide, integrating thermal stress into environmental assessment frameworks may be essential to avoid systematic underestimation of ecological risk in the Anthropocene.

## Acknowledgments

During the preparation of this work, the author(s) used Claude Code and ChatGPT Codex in order to assist with code programming and script optimization. After using this tool/service, the author(s) reviewed and edited the code as needed and take(s) full responsibility for the content and correctness of the final software and data analysis. We thank Dominik Züger and Letizia Spera for the help in the laboratory. We thank the MassSpec Facility at Eawag for the opportunity to measure our samples. We thank Andrew Brown for his review of the English language. We thank Tinna Christensen for assistance in improving the visual presentation of the data. We thank Johanne Græsborg Honoré for the hand drawn Illustrations.

## Author contributions (CRediT)

Conceptualization: MW, MH

Methodology: MW, MH, AA, JR, ML, AF, AM Investigation: MW, MH, AA, JR

Visualization: MW

Funding acquisition: ML, MH, SS

Project administration: MW, ML, MH, SS Supervision: MH, ML, JR

Writing – original draft: MW, MH, ML

Writing – review & editing: MW, MH, ML, SS, JR, AF, AA, AM, AMD

## Data and code availability

All data and code supporting the findings of this study are available at Dryad (….) and maintained at https://github.com/MichaWehrli/GUTS-TDT.

