## Supplementary for "Regulation-compliant pesticide concentrations amplify heatwave lethality in ectotherms"

*Corresponding author. Email: [Micha.Wehrli@eawag.ch](mailto:Micha.Wehrli@eawag.ch)

Table S1. Predicted Environmental Concentrations (PEC_mix_) and EC_10_ Mixture Ratios

Predicted environmental concentrations (PEC_mix_ and effect concentrations (EC_10,mix_) for the tested active ingredients in the pesticide mixtures, expressed on a dry‑weight soil basis (mg kg^-1^). The table includes PEC_mix_ ratios and EC_10,mix_, calculated to quantify the relative contribution and toxicological relevance of each substance within the mixture. These ratios illustrate how individual components compare to the total mixture concentration and allow assessment of concentration addition and mixture toxicity dynamics.

| Substance  (Formulated Product) | Pesticide class | PEC_mix_  mg kg^-1^ _dw soil_ | PEC_mix_  Ratio | EC_10,mix_  mg kg^-1^ _dw soil_ | EC_10,mix_  Ratio |
| --- | --- | --- | --- | --- | --- |
| Difenoconazole  (Slick®) | Fungicide | 0.15 | 0.07 | 7 | 0.04 |
| Fludioxonil  (Maxim® 100FS) | Fungicide | 0.6 | 0.3 | 27 | 0.16 |
| Metamitron  (Sugaro®Gold) | Herbicide | 0.93 | 0.46 | 46 | 0.28 |
| Clomazone  (Cargon®S) | Herbicide | 0.16 | 0.08 | 75 | 0.46 |
| Pirimicarb  (Pirimor®) | Insecticide | 0.19 | 0.09 | 7.3 | 0.05 |

Table S2. Toxicity of the five single-substance formulations and their two fixed-ratio mixtures (EC_10,mix_, PEC_mix_) to *Folsomia candida*, from Wehrli et al. (2026).

LC_10_/LC_50_ (mortality, OECD 232) and EC_10_/EC_50_ (reproduction, OECD 232) were derived from concentration-response models fitted to data reported in Wehrli et al 2026^1^; slope (*b*) and inflection point (*e*) are the corresponding model parameters. LC_x_/EC_x_ are given as mg kg^-1^_dw soil_, with 95 % CI in parentheses and associated standard error. Formulated commercial products are indicated in parentheses beside each single substance. NaN indicates cases where the model's confidence interval could not be estimated.

| Substance | Effect | Slope (*b*) | Inflection point (*e*) | LC_x_ / EC_x_  (mg kg^-1^_dw soil_) | Std. Error  (mg kg^-1^_dw soil_) |
| --- | --- | --- | --- | --- | --- |
| Clomazone  (Cargon®S) | LC_10_ | 4.2 | 220 | 130  (102-159) | 14 |
|  | LC_50_ |  |  | 202  (167-238) | 18 |
| Metamitron  (Sugaro®Gold) | LC_10_ | 1.6 | 14416 | 3470  (NaN-NaN) | NaN |
|  | LC_50_ |  |  | 11431  (NaN-NaN) | NaN |
| Fludioxonil  (Maxim® 100FS) | LC_10_ | 0.76 | 747.1 | 39  (0-85) | 23 |
|  | LC_50_ |  |  | 462  (0-1209) | 371 |
| Difenoconazole  (Slick®) | LC_10_ | 3.9 | 27.4 | 15  (12-19) | 2 |
|  | LC_50_ |  |  | 25  (23-27) | 1 |
| Pirimicarb  (Pirimor®) | LC_10_ | 7 | 11.5 | 8  (6-10) | 1 |
|  | LC_50_ |  |  | 11  (10-12) | 0 |
| Clomazone  (Cargon®S) | EC_10_ | 34 | 109.8 | 103  (100-106) | 2 |
|  | EC_50_ |  |  | 109  (108-110) | 0 |
| Metamitron  (Sugaro®Gold) | EC_10_ | 2.9 | 133.3 | 61  (37-86) | 12 |
|  | EC_50_ |  |  | 118  (77-158) | 20 |
| Fludioxonil  (Maxim® 100FS) | EC_10_ | 0.77 | 681.6 | 36  (0-79) | 21 |
|  | EC_50_ |  |  | 423  (0-1022) | 297 |
| Difenoconazole  (Slick®) | EC_10_ | 2.4 | 22.2 | 9  (6-11) | 1 |
|  | EC_50_ |  |  | 19  (17-21) | 1 |
| Pirimicarb  (Pirimor®) | EC_10_ | 16.8 | 11.4 | 10  (7-13) | 2 |
|  | EC_50_ |  |  | 11  (10-12) | 1 |
| EC_10Mix_ | LC_10_ | 4.59 | 150 | 92 | 11 |
|  |  |  |  | (70-114) |  |
|  | LC_10_ |  |  | 139 | 6 |
|  |  |  |  | (126-151) |  |
| PEC_Mix_ | LC_10_ | 8.1 | 108 | 81 | 9 |
|  |  |  |  | (64-99) |  |
|  | LC_10_ |  |  | 103 | 3 |
|  |  |  |  | (96-110) |  |
| EC_10Mix_ | EC_10_ | 4 | 88 | 50 | 6 |
|  |  |  |  | (39-62) |  |
|  | EC_10_ |  |  | 80 | 3 |
|  |  |  |  | (74-87) |  |
| PEC_Mix_ | EC_10_ | 3.8 | 84 | 46 | 5 |
|  |  |  |  | (37-56) |  |
|  | EC_10_ |  |  | 76 | 3 |
|  |  |  |  | (70-81) |  |

Table S3. Physicochemical Properties and Regulatory Data Sources for the Five Test Pesticide Formulations

Data for the compounds studied and their physicochemical characteristics were obtained from Pesticides Properties DataBase (PPDB) and registration dossiers of the formulations, as well as from Soil Guidance Document for Difenoconazole. All reported ecotoxicological values represent experiments with *Folsomia candida*.

| Compound Class | Compound/Formulation | Structure | Characteristics | | Source |
| --- | --- | --- | --- | --- | --- |
| Herbicides | Clomazone  Cargon®S | 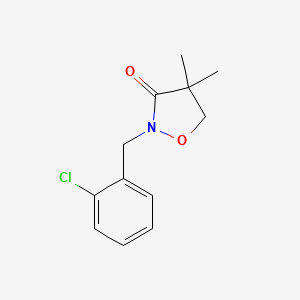 | Formula | C₁₂H₁₄ClNO₂ | ^2^ |
|  |  |  | Exact mass | 239.7 |  |
|  |  |  | pKA | Not applicable |  |
|  |  |  | Log P (pH 7) | 2.58 |  |
|  |  |  | DT50 | 9.7-138 days |  |
|  |  |  | Mode of Action  (Target) | Inhibiting 1-deoxy-D-xylulose 5-phosphate synthase (DXS). Causes disruption of chlorophyll and carotenes synthesis causing chlorosis of the target plants and death due to energy depletion. |  |
|  |  |  | Mode of Action  (Non-Target) | Inhibits embryonic development, and different formulation types significantly affected toxicity manifestations. Disrupts energy metabolism and ATP synthase in mitochondria. Hematotoxicity, Oxidative stress | ^3,3–5^ |
|  |  |  | BAFaquatic  DT50(d) | 40  1 | ^2^ |
|  |  |  | Co-formulants | ≥25 - < 30% Clomazone CAS: 81777-89-1  ≥1 - ≤10% Natriumnitrat CAS:7631-99-4  ≥1 - ≤10% Calciumchlorid CAS: 10043-52-4 | ^6^ |
|  |  |  | Formula | C₁₀H₁₀N₄O | ^2^ |
|  | Metamitron  Sugaro®Gold  (LOT: 2302032535) | 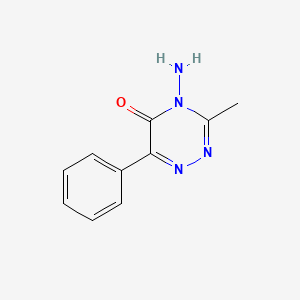 | Exact mass | 202.21 | ^2^  ^2,7,8^ |
|  |  |  | pKA | Not applicable |  |
|  |  |  | Log P (pH 7) | 0.85 |  |
|  |  |  | DT50 | 2.2-44.5 days |  |
|  |  |  | Mode of Action  (Target) | Binds to serine 264 on the D1 protein, blocking photosynthetic electron transport.  Selective, systemic, absorbed mainly by roots and translocated. Inhibits photosynthesis (photosystem II). |  |
|  |  |  | Mode of Action  (Non-Target) | Not Applicable |  |
|  |  |  | BAFaquatic  DT50(d) | 75  1 |  |
|  |  |  | Co-formulants | >= 50 - < 70% Metamitron (ISO) CAS: 41394-05-2  >= 0,25 - < 1% Alcohols, C12-14, ethoxylated CAS:  68439-50-9  >= 0,025 - < 0,036% 1,2-Benzisothiazol-3(2H)-on CAS: 2634-33-5 |  |
|  |  |  |  |  | ^9^ |

| **Compound Class** | **Compound/Formulation** | **Structure** | **Characteristics** | | **Source** |
| --- | --- | --- | --- | --- | --- |
| Fungicides | Fludioxonil  Maxim®100FS  (LOT: POR3K63216) | 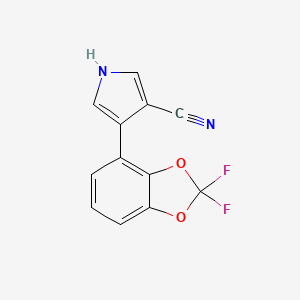 | Formula | C₁₂H₆F₂N₂O₂ | ^2^ |
|  |  |  | Exact mass | 248.19 |  |
|  |  |  | pKA | 0, 14.1 |  |
|  |  |  | Log P (pH 7) | 4.12 |  |
|  |  |  | DT50 | 156.6-513.8 days |  |
|  |  |  | Mode of Action  (Target) | Non-systemic with long residual activity. Inhibits transport-associated phosphorylation of glucose, reducing mycelial growth. Osmotic signal transduction. |  |
|  |  |  | Mode of Action  (Non-Target) | Oxidative Stress, Disrupting Cellular Homeostasis | ^10,11^ |
|  |  |  | BAFaquatic  DT50(d) | 366  0.6 | ^2^ |
|  |  |  | Co-formulants | >= 2.5 - < 10% Fludioxonil (ISO) CAS: 131341-86-1  >= 1 - < 2.5% Poly(oxy-1,2-ethanediyl), α-[tris(1-phenylethyl)phenyl]-ω-hydroxy- CAS: 99734-09-5  >= 0.025 - < 0.05% 1,2-benzisothiazol-3(2H)-one CAS: 2634-33-5  >= 1 - < 10% propane-1,2-diol CAS: 57-55-6 | ^12^ |
|  |  |  | Formula | C₁₉H₁₇Cl₂N₃O₃ | ^2^ |
|  | Difenoconazole  Slick®  (LOT: 1H1/YO,35/S/22  F/BVT 2671204/DI) | 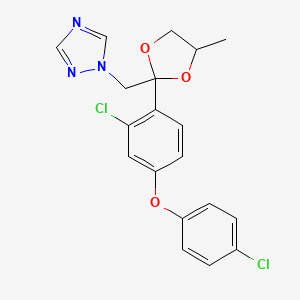 | Exact mass | 406.26 | ^2^  ^13^ |
|  |  |  | pKA | 1.07, Strong acid |  |
|  |  |  | Log P (pH 7) | 4.36 |  |
|  |  |  | DT50 | 53 - 456 days |  |
|  |  |  | Mode of Action  (Target) | Systemic with preventative and curative action. Disrupts membrane function - inhibition of demethylation during ergosterol synthesis by blocking the enzyme 14α-demethylase (CYP51) |  |
|  |  |  | Mode of Action  (Non-Target) | Oxidative Stress, Disrupting Cellular Homeostasis |  |
|  |  |  | BAFaquatic  DT50 (d) | 330  1.0 | ^2^ |
|  |  |  | Co-formulants | >= 50 - < 70% hydrocarbons, C10-C13, aromatics, CAS: NA  >= 20-<25% Difenoconazole (ISO), CAS :  119446-68-3  >= 3 - < 10% calcium bis(dodecylbenzenesulphonate), branched CAS: 78-83-1  >= 2.5 - < 10% alcohols, C16-18 and C18-unsatd., ethoxylated CAS: 78-83-1  >= 1 - < 3% 2-methylpropan-1-ol CAS:78-83-1  >= 0.25 - < 1% naphthalene CAS: 91-20-3  >= 0.1 - < 0.25% Toluene CAS: 108-88-3 | ^14^ |

| **Compound Class** | **Compound/Formulation** | **Structure** | **Characteristics** | | **Source** |
| --- | --- | --- | --- | --- | --- |
| Insecticides | Pirimicarb  Pirimor®  (LOT: SOL0j0249A) | 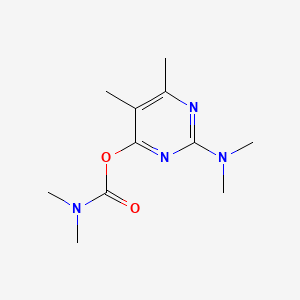 | Formula | C₁₁H₁₈N₄O₂ | ^2^ |
|  |  |  | Exact mass | 238.29 |  |
|  |  |  | pKA | 4.4, Weak base |  |
|  |  |  | Log P (pH 7) | 1.7 |  |
|  |  |  | DT50 | 156.6-513.8 days |  |
|  |  |  | Mode of Action  (Target) | Selective, systemic with contact, stomach and respiratory action. Acetylcholinesterase (AChE) inhibitor. |  |
|  |  |  | Mode of Action  (Non-Target) | AChE Inhibition |  |
|  |  |  | BAFaquatic  BAFaquatic  DT50 | 24  1.5-1.7  NA | ^2,15^ |
|  |  |  | Co-formulants  50% Pirimicarb CAS: 23103-98-2  25-35% Talkum CAS: 14807-96-6  1-5% Dioctylnatriumsulfosuccinat CAS: 577-11-7 | | ^16^ |

Extraction and Quantification of LC-MS/MS pesticide and biotransformation product residues

Extraction and quantification followed our standard protocols ^1^; measurements were processed in the same batch measurement as the previous paper and are summarized below:

Extraction for Analysis of Biota

Collembolans were extracted using liquid extraction ^17^. Briefly, 40 adults were added to an Eppendorf tube and weighed (fresh weight; Mettler Toledo, XSR105, d = 0.01mg). Sequentially, 500 μL of acetonitrile (ACN) and a Lysing Matrix S (Diameter: 3.175mm; MP Biomedicals, Solon, OH, USA) were added. Samples were homogenized for 1 min at 30 hz using a Tissuelyser II (Quiagen, Hilden, Germany), following ultrasonication at 60 °C for 45 min (Elma, Elmasonic S30 H) (720W). Samples were then centrifuged at (16’602 x g) for 10 minutes, and the supernatant was transferred to an amber glass vial (1.5ml). This step was repeated by adding another 500 µL of ACN, ultrasonication, and centrifugation. The combined supernatant was then stored at -20 °C until further processing. Before analysis, 500 µL of the combined supernatant was collected, spiked with 40 µL of the ISTD mix, and evaporated using a Turbovap® LV (Biotage, Charlotte, NC, USA) water bath (30 °C) under a nitrogen flow. Finally, samples were reconstituted with 200 µl of 80% Nanopure water and 20% ACN, vortex-mixed, and transferred to an insert for LC-MS/MS analysis.

Extraction for Analysis of Soil

Soil was extracted using a modified QuEChERS method, maintaining the original salt-to-solvent ratios described by Rösch et al. (2023). Briefly, 1 g of stored (−20 ˚ C), moist (60% WHC), homogenized soil was weighed into a 15 mL Falcon tube. Nanopure water was added to bring the total volume to 1 mL per sample. Samples were briefly vortexed (< 10 s) and mixed on a plate shaker for 10 min, after which acidified acetonitrile (ACN; 2.5% formic acid) was added. Samples were again briefly vortexed (< 10 s), vented to release pressure, and mixed on a plate shaker for 15 min, followed by sonication (Elma, Elmasonic S30 H; 720 W). Subsequently, 1 g of QuEChERS AOAC extraction salt (Thermo Scientific; composed of 0.8 g magnesium sulphate and 0.2 g sodium acetate) was added. Samples were vortexed for 1 min, mixed on a plate shaker for 15 min, sonicated for 10 min (720 W), and then centrifuged for 4 min at 1,788 × g and 4 °C. Following centrifugation, 200 µL of the supernatant was transferred to amber LC vials and stored at −20 °C. Before analysis, samples were diluted 100–10,000-fold using Nanopure water to achieve concentrations within the calibrated LC-MS/MS range (0.5–50,000 ng L⁻¹). Finally, 40 µL of an internal standard (ISTD) mix was added to each sample before LCMS/MS measurement.

Preparation of chemicals

All solvents used were of analytical grade. Methanol (MeOH) and Acetonitrile (ACN) bought from Fischer Chemicals (LC-MS grade). Formic Acid was ordered from Merck (Darmstadt, Germany). Nanopure water was taken from a stationary laboratory water system (Barnstead Nanopure Thermo Scientific, San Jose, USA). Analytical standards were purchased from Sigma-Aldrich, and internal standards (ISTD) were bought from TRC Canada (Winnipeg, Canada).

Stock solutions with a standard concentration of 10 mg L^-1^ were prepared by weighing the available compound solutions and diluting them in ethanol. The Internal Standard (ISTD) stock solution was also prepared by weighing the available compound solutions and diluting them in ethanol. The ISTD solution was diluted once by a factor of hundred to achieve a working solution of 0.1 mg L^-1^. Finally, 40 µl of the ISTD solution was added to all extracted samples before measurement. Subsequently, five working solutions were prepared by diluting the solutions (80% NanoPureWater (NPW) and 20% ethanol), by ten. 1 mg L^-1^ , 0.1 mg L^-1^, 0.01 mg L^-1^, 0.001 mg L^-1^, 0.0001 mg L^-1^. These working solutions were used to prepare 15 analytical standards with a total volume of 1040 µl, by adding 20% acetonitrile (ACN), 80% Nanopure water and 40µl of ISTD mix, ranging from 0.5 ng L^-1^-50000 ng L^-1^. Analytical standards were prepared fresh for each run. All working and standard solutions were kept stored at -20˚ C.

LC -MS/MS analysis

The LC-MS/MS analysis was performed on a triple quadrupole LC-MS/MS system (Agilent 6495 LC/TQ), equipped with an electrospray ionization (ESI) interface (Jet Stream Technology). 50 μL of extract were injected onto a heated (30 °C) Acquity UPLC® HSS T3 column (100 Å, 1.8 μm, 3.0 × 50 mm, Waters) with an Acquity UPLC®HSS T3 VanGuard Precolumn (100 Å, 1.8 μm, 2.1 × 5 mm, Waters). Elution was performed at a flow rate of 0.5ml/min, using nanopure water (A) and MeOH (B), acidified with 0.1% formic acid. ESI was operated in negative and positive modes, with multiple reaction monitoring (MRM). Full details of chemical preparation, method and instrument parameters, including the chromatographic gradient, as well as all parent and product ions (*m/z*) monitored, including their LOQs and LODs, can be found in Tables S.4-8. Recoveries were measured according to Table S9. Measured concentrations were recovery-corrected when recoveries were >±20% of the spiked concentration. This was the case for clomazone (67% in soil), difenoconazole (75% in Collembola, 62% in soil), fludioxonil-CGA339833 (36% in Collembola, 42% in soil), fludioxonil-TP-CGA192155 (68% in Collembola), metamitron (74% in soil) and difenoconazole-alcohol (61% in Collembola, 65% in soil); further details are described in Table S9.

BTPs were quantified using their own reference standard and the parent ISTD. Since no analytical standards were available for 4’,5-dihydroxy clomazone, hydroxymethyl-metamitron, pirimicarb-hydroxy and pirimicarb-desamido, they were semi-quantified using the calibration of the parent compound or in case of 4’,5-dihydroxyclomazone, the standard of aromatic-hydroxy-clomazone, and the parent compound ISTD (Table S7).

Table S4. LC Gradient Program Used for Chromatographic Elution

Gradient programme for the LC separation, showing the flow rates and solvent composition of water (H₂O) and methanol (MeOH) over time, along with the corresponding system pressure. The gradient starts at 80% H₂O and 20% MeOH at 0.5 ml/min, followed by a linear shift to a highly organic phase (5% H₂O, 95% MeOH) at 8.5 min, which is maintained until 10.5 min to ensure elution of late‑retained analytes. The method then returns to initial conditions at 11.0 min (80% H₂O, 20% MeOH) to re‑equilibrate the column. System pressure remained stable at 800 bar throughout the run.

| Time (min) | H_2_O (µL min^-1^)  (A) | H_2_O (%)  (A) | MeOH (µL min^-1^)  (B) | MeOH (%)  (B) | Max. Pressure (bar) |
| --- | --- | --- | --- | --- | --- |
| 0.5 | 400 | 80 | 100 | 20 | 800 |
| 8.5 | 25 | 5 | 475 | 95 | 800 |
| 10.5 | 25 | 5 | 475 | 95 | 800 |
| 11.0 | 400 | 80 | 100 | 20 | 800 |

Table S5. Source Parameters used for MS/MS measurement

Optimised electrospray ionisation (ESI) source parameters used for positive and negative ion modes during LC–MS/MS analysis. The table lists gas temperature, drying gas flow, nebuliser pressure, sheath gas temperature and flow, capillary voltage and nozzle/charging voltage. Identical settings were applied in both polarities except for the capillary voltage, which was adjusted to 3500 V (positive mode) and 3000 V (negative mode) to ensure optimal ionisation efficiency of all analytes.

| Parameter | Value (+) | Value (-) |
| --- | --- | --- |
| Gas Temp (°C) | 250 | 250 |
| Gas Flow (l/min) | 15 | 15 |
| Nebuliser (psi) | 25 | 25 |
| Sheath Gas Temp  (°C) | 325 | 325 |
| Sheath Gas Flow  (l/min) | 12 | 12 |
| Capillary (V) | 3500 | 3000 |
| Nozzle  Voltage/Charging (V) | 1500 | 1500 |

Table S6. Ion Funnel Parameters

Ion funnel radio‑frequency (RF) settings applied under positive and negative electrospray ionization modes. The table lists high‑pressure and low‑pressure RF voltages separately for each polarity, representing the optimized conditions used to guide and focus ions through the ion funnel region while minimizing ion losses and ensuring stable transmission into the mass analyser.

| Pos High Pressure RF | 200 |
| --- | --- |
| Pos Low Pressure RF | 100 |
| Neg High Pressure RF | 90 |
| Neg Low Pressure RF | 60 |

Table S7. Optimized LC–MS/MS acquisition parameters

Retention times and method sensitivity (LOD and LOQ in ng kg^-1^) for target analytes and their corresponding isotopically labelled internal standards (ISTD). The table includes precursor–product ion transitions, ionization mode, compound type, associated standards, semi-quantifications and internal standards as well as chromatographic retention times used for quantification. *Difenoconazole quantifier (253) interacted with another compound and was swapped with the qualifier transition

| Compound | Main Transition (m/z) | Parent Ion | Type | ISTD | Calibration Standard | RT | LOD (µg L^-1^) | LOQ Soil (µg L^-1^) | LOQ Collembola (µg L^-1^) |
| --- | --- | --- | --- | --- | --- | --- | --- | --- | --- |
| Clomazone | 240.1 -> 124.9 | [M+H]+ | Target | Clomazone-D4 | Clomazone | 7 | 0.001 | 1.5 | 0.65 |
| aromatic-hydroxy-Clomazone | 256.1 -> 125.0 | [M+H]+ | Target | Clomazone-D4 | aromatic-hydroxy-Clomazone | 6 | 0.001 | 0.0025 | 0.0025 |
| 4’,5-dihydroxy Clomazone | 272.1 -> 140.0 | [M+H]+ | Target | Clomazone-D4 | aromatic-hydroxy-Clomazone | 5.7 | 0.001 | 0.0025 | 0.0025 |
| Clomazone-D4 | 244.11 -> 129 | [M+H]+ | ISTD |  | ISTD | 7 | NA | NA | NA |
| Difenoconazole | 406.1 -> 250.9 | [M+H]+ | Target | Difenoconazole-D4 | Difenoconazole | 8.6 | 0.001 | 0.25 | 0.02 |
| CGA-205374 (Difenoconazole-ketone) | 348.0 -> 251.0 | [M+H]+ | Target | Difenoconazole-D4 | CGA-205374 (Difenoconazole-ketone) | 7.8 | 0.001 | 0.05 | 0.0025 |
| Difenoconazole-alcohol (CGA-205375) | 350.1 -> 70.1* | [M+H]+ | Target | Difenoconazole-D4 | Difenoconazole-alcohol (CGA-205375) | 7.9 | 0.001 | 0.05 | 0.0025 |
| Difenoconazole-D4 | 410.1 -> 192 | [M+H]+ | ISTD |  | ISTD | 8.6 | NA | NA | NA |
| Fludioxonil | 247 -> 179.9 | [M-H]- | Target | Fludioxonil-13C3 | Fludioxonil | 7.3 | 0.0025 | 2.75 | 0.6 |
| Fludioxonil-CGA-339833 | 313.0 -> 248.9 | [M+H]- | Target | Fludioxonil-13C3 | Fludioxonil-CGA-339833 | 4.8 | 0.25 | 0.5 | 0.5 |
| Fludioxonil-CGA-192155 | 201.0 -> 91.0 | [M+H]- | Target | Fludioxonil-13C3 | Fludioxonil-CGA-192155 | 6.1 | 0.01 | 0.5 | 0.025 |
| Fludioxonil-13C3 | 250 -> 182.9 | [M-H]- | ISTD |  | ISTD | 7.4 | NA | NA | NA |
| Metamitron | 203.1 -> 175.1 | [M+H]+ | Target | Metamitron-D5 | Metamitron | 3.8 | 0.01 | 8.15 | 1.1 |
| hydroxymethyl-Metamitron | 219.1 -> 104.0 | [M+H]+ | Target | Metamitron-D5 | Metamitron | 3 | 0.001 | 0.0025 | 0.02 |
| Metamitron-D5 | 208.1 -> 180.1 | [M+H]+ | ISTD |  | ISTD | 3.8 | NA | NA | NA |
| Metamitron-desamino | 188.1 -> 77.1 | [M+H]+ | Target | Metamitron-D5 | Metamitron-desamino | 3.9 | 0.0025 | 1 | 0.05 |
| Pirimicarb | 239.2 -> 72.1 | [M+H]+ | Target | Pirimicarb-D6 | Pirimicarb | 3.8 | 0.001 | 0.32 | 0.0026 |
| Pirimicarb-desmethyl | 225.1 -> 72.1 | [M+H]+ | Target | Pirimicarb-D6 | Pirimicarb-desmethyl | 3.9 | 0.025 | 0.05 | 0.05 |
| Pirimicarb-desmethyl-formamido | 253.1 -> 72.1 | [M+H]+ | Target | Pirimicarb-D6 | Pirimicarb-desmethyl-formamido | 5.7 | 0.001 | 0.0025 | 0.0025 |
| Pirimicarb-desamido | 168.1 -> 98.2 | [M+H]+ | Target | Pirimicarb-D6 | Pirimicarb | 2.7 | 0.001 | 0.0025 | 0.0025 |
| Pirimicarb-hydroxy | 255.1 -> 198.1 | [M+H]+ | Target | Pirimicarb-D6 | Pirimicarb | 4.6 | 0.001 | 0.0025 | 0.0025 |
| Pirimicarb-D6 | 245.2 -> 78.1 | [M+H]+ | ISTD |  | ISTD | 3.8 | NA | NA | NA |

Table S8. LC–MS/MS source and acquisition parameters for all analytes

Including precursor and product ion m/z values, quadrupole resolution settings (MS1 and MS2), fragmentation voltage, collision energy, cell accelerator voltage, retention time and window, ion polarity and ionization mode of the parent ion used for quantification. *Difenoconazole quantifier (253) interacted with another compound and was swapped with the qualifier transition

| Cpd Name | Quantification | Prec Ion | Prod Ion | Frag (V) | CE (V) | Cell Acc (V) | Ret Time (min) | Ret Window | Polarity | **Parent Ion** |
| --- | --- | --- | --- | --- | --- | --- | --- | --- | --- | --- |
| Clomazone | Standard | 240.1 | 124.9 | 380 | 20 | 2 | 7 | 2 | Positive | [M+H]+ |
| Clomazone | Standard | 240.1 | 99 | 380 | 60 | 4 | 7 | 2 | Positive | [M+H]+ |
| Clomazone | Standard | 240.1 | 89 | 380 | 56 | 4 | 7 | 2 | Positive | [M+H]+ |
| Clomazone-D4 | ISTD | 244.11 | 129 | 380 | 28 | 5 | 7 | 2 | Positive | [M+H]+ |
| Clomazone-D4 | ISTD | 244.11 | 93.1 | 380 | 68 | 5 | 7 | 2 | Positive | [M+H]+ |
| aromatic-hydroxy-Clomazone | Standard | 256.08 | 125 | 380 | 36 | 5 | 6 | 2 | Positive | [M+H]+ |
| aromatic-hydroxy-Clomazone | Standard | 256.08 | 89.1 | 380 | 64 | 5 | 6 | 2 | Positive | [M+H]+ |
| 4’,5-dihydroxy Clomazone | Semi-Quantification | 272.1 | 140 | 380 | 25 | 4 | 5.7 | 2 | Positive | [M+H]+ |
| 4’,5-dihydroxy Clomazone | Semi-Quantification | 272.1 | 125 | 380 | 30 | 4 | 5.7 | 2 | Positive | [M+H]+ |
| 4’,5-dihydroxy Clomazone | Semi-Quantification | 272.1 | 89 | 380 | 56 | 4 | 5.7 | 2 | Positive | [M+H]+ |
| Difenoconazole | Standard | 406.1 | 337 | 380 | 10 | 2 | 8.6 | 2 | Positive | [M+H]+ |
| Difenoconazole | Standard | 406.1 | 250.9 | 380 | 28 | 5 | 8.6 | 2 | Positive | [M+H]+ |
| Difenoconazole | Standard | 406.1 | 110.9 | 380 | 72 | 5 | 8.6 | 2 | Positive | [M+H]+ |
| Difenoconazole-D4 | Standard | 410.1 | 254.9 | 380 | 32 | 5 | 8.6 | 2 | Positive | [M+H]+ |
| Difenoconazole-D4 | Standard | 410.1 | 192 | 380 | 56 | 5 | 8.6 | 2 | Positive | [M+H]+ |
| Difenoconazole-D4 | Standard | 410.1 | 115 | 380 | 72 | 5 | 8.6 | 2 | Positive | [M+H]+ |
| CGA-205374 (Difenoconazole-ketone) | Standard | 348.03 | 251 | 380 | 28 | 5 | 7.8 | 2 | Positive | [M+H]+ |
| CGA-205374 (Difenoconazole-ketone) | Standard | 348.03 | 75.1 | 380 | 80 | 5 | 7.8 | 2 | Positive | [M+H]+ |
| Difenoconazole-alcohol (CGA-205375) | Standard | 350.05 | 253* | 380 | 28 | 5 | 7.9 | 2 | Positive | [M+H]+ |
| Difenoconazole-alcohol (CGA-205375) | Standard | 350.05 | 70.1* | 380 | 24 | 5 | 7.9 | 2 | Positive | [M+H]+ |
| Fludioxonil | Standard | 247.03 | 179.9 | 380 | 32 | 5 | 7.4 | 2 | Negative | [M-H]- |
| Fludioxonil | Standard | 247.03 | 125.9 | 380 | 36 | 5 | 7.4 | 2 | Negative | [M-H]- |
| Fludioxonil | Standard | 247 | 180.4 | 380 | 24 | 2 | 7.4 | 2 | Negative | [M-H]- |
| Fludioxonil | Standard | 247 | 126 | 380 | 32 | 2 | 7.4 | 2 | Negative | [M-H]- |
| Fludioxonil  -13C3 | Standard | 250.4 | 221.9 | 380 | 32 | 5 | 7.4 | 2 | Negative | [M-H]- |
| Fludioxonil  -13C3 | Standard | 250.4 | 128.9 | 380 | 36 | 5 | 7.4 | 2 | Negative | [M-H]- |
| Fludioxonil-CGA-339833 | Standard | 313.03 | 248.9 | 380 | 8 | 5 | 4.8 | 2 | Negative | [M-H]- |
| Fludioxonil-CGA-339833 | Standard | 313.03 | 221.9 | 380 | 20 | 5 | 4.8 | 2 | Negative | [M-H]- |
| Fludioxonil-CGA-192155 | Standard | 201 | 156.9 | 380 | 4 | 5 | 6.1 | 2 | Negative | [M-H]- |
| Fludioxonil-CGA-192155 | Standard | 201 | 91 | 380 | 20 | 5 | 6.1 | 2 | Negative | [M-H]- |
| Metamitron | Standard | 203.1 | 175.1 | 380 | 12 | 6 | 3.9 | 2 | Positive | [M+H]+ |
| Metamitron | Standard | 203.1 | 104.1 | 380 | 20 | 6 | 3.9 | 2 | Positive | [M+H]+ |
| Metamitron-D5 | Standard | 208.13 | 180.1 | 380 | 20 | 7 | 3.8 | 2 | Positive | [M+H]+ |
| Metamitron-D5 | Standard | 208.13 | 109 | 380 | 32 | 7 | 3.8 | 2 | Positive | [M+H]+ |
| Metamitron-desamino | Standard | 188.08 | 160 | 380 | 20 | 4 | 4 | 2 | Positive | [M+H]+ |
| Metamitron-desamino | Standard | 188.08 | 77.1 | 380 | 36 | 4 | 4 | 2 | Positive | [M+H]+ |
| hydroxymethyl-Metamitron | Semi-Quantification | 219.1 | 219.1 | 380 | 0 | 2 | 3 | 2 | Positive | [M+H]+ |
| hydroxymethyl-metamitron | Semi-Quantification | 219.1 | 173.1 | 380 | 12 | 6 | 3 | 2 | Positive | [M+H]+ |
| hydroxymethyl-Metamitron | Semi-Quantification | 219.1 | 104 | 380 | 20 | 6 | 3 | 2 | Positive | [M+H]+ |
| Pirimicarb | Standard | 239.15 | 182.1 | 380 | 12 | 2 | 4 | 2 | Positive | [M+H]+ |
| Pirimicarb | Standard | 239.15 | 72.1 | 380 | 20 | 2 | 4 | 2 | Positive | [M+H]+ |
| Ppirimicarb-desmethyl | Standard | 225.14 | 168.1 | 380 | 8 | 3 | 3.7 | 2 | Positive | [M+H]+ |
| Pirimicarb-desmethyl | Standard | 225.14 | 72.1 | 380 | 20 | 3 | 3.7 | 2 | Positive | [M+H]+ |
| Pirimicarb-desmethyl-formamido | Standard | 253.13 | 152 | 380 | 28 | 5 | 5.7 | 2 | Positive | [M+H]+ |
| Pirimicarb-desmethyl-formamido | Standard | 253.13 | 72.1 | 380 | 24 | 5 | 5.7 | 2 | Positive | [M+H]+ |
| Pirimicarb-desamido | Semi-Quantification | 168.12 | 98.2 | 380 | 20 | 5 | 2.7 | 2 | Positive | [M+H]+ |
| Pirimicarb-desamido | Semi-Quantification | 168.12 | 71.2 | 380 | 32 | 2 | 2.7 | 2 | Positive | [M+H]+ |
| hydroxymethyl-Pirimicarb | Semi-Quantification | 255.1 | 198.1 | 380 | 12 | 2 | 4.6 | 2 | Positive | [M+H]+ |
| hydroxymethyl-Pirimicarb | Semi-Quantification | 255.1 | 180.1 | 380 | 12 | 2 | 4.6 | 2 | Positive | [M+H]+ |
| hydroxymethyl-Pirimicarb | Semi-Quantification | 255.1 | 72 | 380 | 20 | 2 | 4.6 | 2 | Positive | [M+H]+ |
| Pirimicarb-D6 | Standard | 245.19 | 185.1 | 380 | 16 | 4 | 3.9 | 2 | Positive | [M+H]+ |
| Pirimicarb-D6 | Standard | 245.19 | 78.1 | 380 | 32 | 4 | 3.9 | 2 | Positive | [M+H]+ |

Table S9. Analyte recoveries from soil and biota samples

Mean recoveries (± standard error) for each compound obtained from three sample matrices: empty matrix controls (blank spiked procedure for collembola), Collembola (biological matrix), and soil. The table reports both the absolute recovered concentration (Mean ± SE, µg L^-1^, expressed as the equivalent spiked-stock concentration recovered) and the corresponding percentage recovery for each matrix, providing an overview of extraction efficiency and matrix-specific method performance. Collembola was spiked at two levels (10 µL and 100 µL of a 100 µg L^-1^ stock; n = 6, pooled); soil was spiked with 100 µL of a 1 mg L^-1^ stock (n = 3); empty-matrix controls were spiked with 10 µL of a 100 µg L^-1^ stock (n = 3).

| Compound | Recovery Empty  Mean + SE | Recovery Empty (%) | Recovery Collembola  Mean + SE | Recovery Collembola (%) | Recovery Soil  Mean + SE | Recovery Soil (%) |
| --- | --- | --- | --- | --- | --- | --- |
| Metamitron | 126 ± 1.1 | 126 | 89.1 ± 2.3 | 89 | 74 ± 10.6 | 74 |
| Metamitron-desamino | 163.3 ± 0.7 | 163 | 99.7 ± 2.8 | 100 | 103.4 ± 13.1 | 103 |
| Pirimicarb | 148.4 ± 5.6 | 148 | 97.2 ± 6 | 97 | 89.2 ± 5.6 | 89 |
| Pirimicarb-desmethyl | 137.2 ± 4.6 | 137 | 90 ± 7.9 | 90 | 89.9 ± 18.8 | 90 |
| Pirimicarb-desmethyl-formamido | 155.1 ± 2.7 | 155 | 97.6 ± 9.3 | 98 | 90.9 ± 19.1 | 91 |
| Clomazone | 76.6 ± 3.5 | 77 | 85.9 ± 2.3 | 86 | 67.5 ± 12.1 | 68 |
| aromatic-hydroxy-Clomazone | 139.1 ± 2.7 | 139 | 90.9 ± 3.7 | 86 | 83.8 ± 19 | 84 |
| Fludioxonil | 116.5 ± 3.2 | 117 | 84.7 ± 2 | 85 | 65.5 ± 13.2 | 66 |
| Fludioxonil-CGA-339833 | 13.2 ± 4.4 | 13 | 36.3 ± 1.7 | 36 | 41.7 ± 20 | 42 |
| Fludioxonil-CGA-192155 | 90.5 ± 2.4 | 90 | 68.2 ± 2.8 | 68 | 44.2 ± 14.1 | 44 |
| Difenoconazole | 116.2 ± 2.4 | 116 | 75.5 ± 4.6 | 75 | 61.6 ± 15.5 | 62 |
| CGA-205374 (Difenoconazole-ketone) | 128.6 ± 4.3 | 129 | 101.8 ± 5.3 | 102 | 65 ± 8 | 65 |
| Difenoconazole-alcohol (CGA-205375) | 135 ± 13 | 135 | 64 ± 6 | 65 | 61 ± 13 | 61 |

Supplementary Text S1. The MD-GUTS-T source model and the TDT adaptation

The source model describes thermal injury as a dynamic, dimensionless damage state, *DT(t)*, that relaxes toward a temperature-dependent steady state and is repaired when temperature falls below a critical threshold, *Tc*. Hazard accrues in proportion to damage in excess of the no-damage reference state *DT* = 1, and survival probability ST(t) declines under total hazard (thermal plus background):

|  | $\frac{dD_{T}}{dt}=k_{T}\left( \max\left( e^{\alpha\left( T-T_{c} \right)}, 1 \right)-D_{T}\left( t \right) \right)$ | M1 |
| --- | --- | --- |
|  | $h_{T}\left( t \right)=b_{T}\left( D_{T}\left( t \right)-1 \right)$ | M2 |
|  | $\frac{dS_{T}}{dt}=-\left( h_{T}\left( t \right)+h_{b}\left( t \right) \right)S_{T}\left( t \right)$ | M3 |

with initial conditions *DT*(0) = 1 and *ST*(0) = 1. Five parameters govern this system: *kT* (dominant rate of damage accrual and repair, day^-1^), *α* (temperature-scaling coefficient, °C^-1^), *Tc* (critical temperature at which damage accrual begins to exceed repair, °C), *hb* (background hazard, day^-1^), and *bT* (killing-rate coefficient, day^-1^).

In the source publication, *Tc* is fixed a priori from independent biological knowledge (the organism's acclimation temperature) rather than estimated from the survival data being modeled. The remaining four parameters (*kT*, *α*, *hb*, *bT*) are estimated jointly by nonlinear optimization of Eqs. (M1)–(M3) against constant-temperature survival time-course data, using a parameter-space-exploration algorithm. This is a direct, simultaneous fit of the full dynamic model to raw survival curves recorded at each tested constant temperature.

The governing equations are retained without modification from the source model; only the notation is slightly changed. Using D(t) for the damage state, S(t) for survival, and h(t) for the instantaneous hazard:

$$\frac{dD}{dt}=k_{T}\left( D\left( T \right)-D \right)$$

(8)

$$D\left( T \right)=e^{\alpha\left( T-T_{c} \right)}\quad\mathrm{for}T>T_{c}$$

(9a)

$$D\left( T \right)=1\quad\mathrm{for}T\leq T_{c}$$

(9b)

$$h\left( t \right)=b_{T}\cdot\max\left( 0, D\left( t \right)-1 \right)$$

(10)

$$\frac{dS}{dt}=-\left( h\left( t \right)+h_{b} \right)S\left( t \right)$$

(11)

with D(0) = 1, S(0) = 1.

The treatment-specific subscript *T* of Eqs. M1–M3 is dropped here purely for notational economy, since a single thermal-damage state is tracked per treatment. Equations (9a)–(9b) are algebraically equivalent to the *max(exp(α(T−Tc)), 1)* term of Eq. (M1); Eq. (10) is Eq. (M2) with an explicit floor at zero, which is redundant but harmless given that *D(t)* ≥ 1 is guaranteed by Eqs. (8)–(9b) once *D(0) = 1*.

Empirical Input: The Thermal Death Time (TDT) Regression

As defined above (Eq.7), the empirical descriptor of thermal sensitivity is available for the present dataset: a per-treatment ordinary least-squares regression of the median lethal time (Lt_50_, minutes) against constant exposure temperature *T* (°C), fitted to time-to-death data obtained across a range of constant temperatures. The thermal sensitivity parameter *z = −1/b* (°C) is the temperature interval required to change Lt_50_ by one order of magnitude ^18^.

Parameter Derivation

Temperature-scaling coefficient, α

α is obtained directly from the TDT slope. Because *z* is, by definition, the temperature interval over which Lt_50_ changes by a factor of ten (one order of magnitude), expressing this decadal change as an exponential rate with coefficient α requires exp(*α*·*z*) = 10, giving:

$$\alpha=\frac{\ln\left( 10 \right)}{z}=\ln\left( 10 \right)\cdot\left( -b \right) \left[ \circ C^{-1} \right]$$

(12)

This is the standard conversion between a thermal-sensitivity (TDT) slope and an exponential rate-law coefficient.

Critical temperature, *Tc*

*Tc* is estimated per treatment from an independent dynamic survival dataset (a monotonic, gradually increasing temperature exposure, distinct from the constant-temperature data used for Eq. 5), as the temperature at which fitted survival first falls to 99 % (T99) in a quasibinomial generalized linear model, survival ~ Treatment × temperature (logit link), with 95 % confidence intervals obtained by the delta method (Table S11). Tc is thus an empirically determined, treatment-specific quantity rather than a value transferred from prior literature.

Killing-rate coefficient, *bT*

*bT* is derived so that, under constant temperature, the model reproduces the empirical TDT relationship (Eq. 7) as closely as the model structure permits. At constant *T* > *Tc*, and for *kT* fast relative to the assay duration, damage approaches its steady state *D(T)* = *exp(α(T−Tc))* (Eq. 9a), so hazard becomes quasi-constant:

$$h_{\left( T \right)}=b_{T}\left( D_{ss}\left( T \right)-1 \right)=b_{T}\left( e^{\alpha\left( T-T_{c} \right)}-1 \right)$$

(13)

Under constant hazard, Eq. (11) integrates directly to *S(t) = exp(−h·t)*, giving a model-implied median lethal time of Lt_50_ model = *ln(2)/h*.

Equation (7) implies an equivalent constant-hazard rate *λ* at any *T*:

$$\lambda\left( T \right):=\frac{\ln\left( 2 \right)}{Lt50\left( T \right)_{\mathrm{days}}}=\frac{\ln\left( 2 \right)\cdot1440}{{10}^{a+bT}}$$

(14a)

With Eq. 12 (definition of *α := ln(10)·(−b))*, and using *10^((−b)T) = exp(αT)* we can write

$$\lambda\left( T \right)=\ln\left( 2 \right)\cdot1440\cdot{10}^{-a} e^{\alpha T}$$

(14b)

The factor 1440 converts Lt_50_ from minutes to days, matching the ‘per day’ unit of hazard.

We now have two equations describing the hazard rate, but because *λ(T)* is a pure exponential in *T*, and *h(T)* is that same-shape exponential minus a constant bT, we cannot determine a single constant *bT* at every *T* (due to the “−1” offset in Eq. (13)). Nevertheless, for an approximation of *bT* we can isolate the exponential part of each side:

$$b_{T} e^{-\alpha T_{c}} e^{\alpha T}=\ln\left( 2 \right)\cdot1440\cdot{10}^{-a} e^{\alpha T}$$

(15)

Both sides of the equation are now (constant) × *exp(αT)* — the same exponential rate in *T*. Two same-rate exponentials that agree at one point agree at every point — so matching them at a single *T* is enough. Now we can solve for *bT*:

$$b_{T}=\ln\left( 2 \right)\cdot1440\cdot{10}^{-a} e^{\alpha T_{c}}=\ln\left( 2 \right)\cdot1440\cdot{10}^{\left( -b \right)T_{c}-a}$$

(16)

Setting *bT* equal to *λ(T)* evaluated at *T = Tc* produces an exact cancellation of the exponential term at every *T*, not only at *Tc*.

As a probe, substituting Eq. (16) into *bT·exp(α(T−Tc))* confirms the cancellation:

$$b_{T} e^{\alpha\left( T-T_{c} \right)}=\ln\left( 2 \right)\cdot1440\cdot{10}^{\left| b \right|T_{c}-a}\cdot{10}^{\left| b \right|\left( T-T_{c} \right)}=\ln\left( 2 \right)\cdot1440\cdot{10}^{\left| b \right|T-a}=\lambda\left( T \right)$$

(17)

for all T.

Substituting back into Eq. (7) yields

$$h\left( T \right)=b_{T}\left( e^{\alpha\left( T-T_{c} \right)}-1 \right)=\lambda\left( T \right)-b_{T}$$

(18)

The residual term *−bT* is a constant additive offset: negligible relative to *λ(T)* at temperatures well above Tc (where *λ(T)* is large), and proportionally larger as *T* approaches *Tc*. Equation (15) therefore leads to reproducing the TDT-implied hazard exactly at *T = Tc* (when the hazard is zero), and asymptotically at temperatures above it. Because the treatment-specific intercept a enters Eq. (16) explicitly, treatments with a lower intercept (shorter Lt_50_ at every *T*) receive a correspondingly higher *bT*, so treatment differentiation is carried by both α and the calibrated *T_c_*, not by α alone.

Damage-repair rate, *kT*, and background hazard, *hb*

Neither *kT* nor *hb* is recoverable from constant-temperature TDT data: a constant-temperature assay resolves only the net outcome of damage accrual and repair acting together (via Lt_50_), not their individual kinetics. Both parameters are therefore retained as fixed constants common to all treatments: *hb* = 0 day⁻¹ (no significant background mortality assumed for healthy, non-heat-stressed laboratory stock), and *kT* assigned a literature-informed value consistent with fast repair/accrual kinetics expected for the organism's body size, rather than estimated from the same data used for calibration or validation of the other parameters.

Because our static assays begin at temperatures already at or above each treatment's *T_c_*, they contain no benign-temperature window in which background mortality could be independently estimated. Independent longevity data for the same species ^19^, which followed *F. candida* to death at seven constant temperatures between 0 and 30 °C, imply a background hazard rate of ~0.02-0.03 d^-1^ even at 30 °C, the highest temperature tested and the one closest to our own *T_c_* values. This is negligible relative to heat-driven mortality in our assays and supports *hb*=0 as a reasonable simplification.

Numerical Solution Method

Equations (2)–(5) are solved numerically using an adaptive-step ODE solver (LSODA; relative tolerance 10^-6^, absolute tolerance 10^-8^). Survival is not integrated directly via Eq. (11); a cumulative-hazard state *H(t)* is introduced instead:

$$\frac{dH}{dt}=h\left( t \right)+h_{b},\quad\quad H\left( 0 \right)=0$$

(19)

$$S\left( t \right)=e^{-H\left( t \right)}$$

(20)

This reformulation changes only the numerical representation of survival, from a multiplicative state (*S*) to an additive, log-hazard state (*H*), which avoids numerical underflow of *S* at high cumulative hazard. No parameter, threshold, or predicted trajectory differs between the two representations.

Table S10. Comparison of the source GUTS-T model and adapted GUTS-T (TDT) model used in this analysis

The governing equations (Eqs. 2–5, equivalent to Eqs. M1–M3) are unchanged between the source model and the adapted model. The two parameterizations differ only in the estimation procedure applied to each of the five parameters, summarized below.

| Parameter | Source model (Mangold-Döring et al., 2023)^20^ | Adapted model (this application) |
| --- | --- | --- |
| *α, k_T_, h_b_,* b_T_ | Estimated jointly by nonlinear regression of Eqs. (M1)–(M3) against raw constant-temperature survival time-courses (BYOM parameter-space exploration). | α and b_T_ derived analytically from an independently fitted TDT regression (Eqs. 12, 16); *k_T_* and *h_b_* fixed constants (§5.4). |
| *T_c_* | Fixed a priori from independent biological knowledge (organism acclimation temperature); not estimated from the modelled survival data. | Estimated per treatment from independent dynamic (ramping) survival data via a T_99_ threshold model (§5.2). |
| Fit target for *α, b_T_* | The same constant-temperature survival curves used for model validation. | The TDT regression (Eq. 7), a separately fitted, more extensively replicated descriptor; dynamic (ramp) data are reserved for validation rather than parameter fitting. |
| Reproduction of constant-T data | Depends on the joint nonlinear fit; not guaranteed to be exact. | Exact at *T = T_c_* and asymptotic elsewhere (Eq. 17); deviation is bounded and quantifiable, concentrated near *T_c_*. |
| Parameter identifiability | *α, k_T_, b_T_, h_b_* estimated simultaneously from one dataset; *k_T_* and *b_T_* reported with wide confidence intervals in the source calibration. | *α* and *b_T_* obtained by closed-form algebraic derivation from Eqs. (12) and (16); *k_T_* and *h_b_* held fixed rather than estimated, so no confidence interval is generated for these two parameters by the present procedure. |

Fig. S1. Structure of the temperature damage–repair–hazard model used to link TDT-derived parameters to dynamic survival predictions

Model inputs (green) are the static TDT regression (slope *b*, intercept *a*; Eq. 7) and the temperature exposure profile *T(t)*, which together parameterize a four-state damage–repair–hazard cascade (blue (damage state), orange (Hazard), red (Output)) adapted from Mangold-Döring et al. (2023). Damage *D* accumulates or is repaired at a fixed rate *kT* toward a temperature-dependent steady state *D(T)*, which switches from 1 (no damage, repair-dominated) to an exponentially increasing function of *T* once the critical temperature *Tc* is exceeded. The hazard rate *h(t)* becomes non-zero once damage exceeds the no-damage reference state (*D* > 1), scaled by the killing-rate coefficient *bT*, which is itself derived analytically from *a*, *b*, and *Tc* so that the model reproduces the empirical TDT-implied Lt_50_ at *T* = *Tc* (Eq. 16). Survival probability *S(t)* then declines as the exponential of cumulative hazard, including a fixed background hazard term *h_bg_*. All parameters except *Tc* (calibrated per treatment from the T_99_ of an independent ramping-temperature assay) are derived in closed form from the static TDT regression, allowing the model to be parameterized without any additional nonlinear fitting to dynamic survival data.

TDT regression

Slope *b*, intercept *a*, *T_c_*

Temperature

T(t), forcing variable

Damage dynamics

$$\frac{dD}{dt}=kT*(D\left( T \right)-D)$$

Steady-state injury

$D\left( T \right)=\exp\left[ \alpha\left( T-T_{c} \right) \right]$ *if T > T_c_; else* $D\left( T \right)=1$

Hazard rate

$$h\left( t \right)=bT*max(0, D-1)$$

Survival

$$\frac{dS}{dt}=- \left[ h\left( t \right)+h_{bg} \right]*S$$

Killing rate bT

$$b_{T}=\ln\left( 2 \right)x 1440 x {10}^{\left| b \right|*T_{c}-a}[{day}^{-1}]$$

Table S11. GUTS-T model parameters for Control and PEC_mix_, derived from the TDT regression (Eq. 7) and the *bT* closed-form solution (Eq. 16).

Final parameter values for the Mangold-Döring damage–repair–hazard model, as adapted and parameterized for thermal death time (TDT) data in Control and PEC_mix_ animals. The TDT regression slope (*b*) and intercept (*a*) are fitted per treatment (Eq. 7) and used to derive thermal sensitivity (*z* = −1/*b*) and the temperature-scaling coefficient (α, Eq. 12). Critical temperature (*T_c_*) is the per-treatment T99 threshold from the graduated-ramp survival assay (Table S11). The killing-rate coefficient (*bT*) is obtained from the closed-form solution in Eq. 16 and, together with Tc and α, fully determines the treatment-specific hazard function. Damage-repair rate (*kT*) and background hazard (*hb*) are fixed and shared across treatments, as described in the model derivation above.

| Parameter | Symbol | Control | PEC_mix_ | Units / status |
| --- | --- | --- | --- | --- |
| TDT regression slope | *b* | −0.3374 | −0.3136 | per-treatment, from Eq. (7) |
| TDT regression intercept | *a* | 13.806 | 12.893 | per-treatment, from Eq. (7) |
| Thermal sensitivity | *z =* −1/*b* | 2.964 | 3.189 | °C per decade |
| Critical temperature | *T_c_* | 31.80 | 30.29 | °C; per-treatment |
| Temperature-scaling coefficient | *α* | 0.7769 | 0.7221 | °C⁻¹; per-treatment |
| Killing-rate coefficient | *b_T_* | 0.8366 | 0.4028 | day⁻¹; per-treatment, Eq. 12 |
| Damage-repair rate | *k_T_* | 24 | 24 | day⁻¹; fixed, shared |
| Background hazard | *h_b_* | 0 | 0 | day⁻¹; fixed, shared |

Fig. S2. Application of the Damage–Repair–Hazard Model to ERA5-Land Hourly Soil Temperature Data

ERA5-Land hourly soil temperature (variable stl1, 1950–2026) and treatment-specific parameters from the static TDT regression (slope b, intercept a, and critical temperature Tc, for Control and PEC mix; Eq. 7) jointly parameterize the damage–hazard model (Eqs. 8–20), run independently for every grid cell. Per-cell outputs — final survival probability (S), cumulative excess damage-exposure time (DET) and maximum temperature reached (Tmax) — are quality-controlled and land–sea masked to exclude non-terrestrial cells and cells exceeding the TDT's empirical temperature range. Cleaned outputs are aggregated into per-year climatologies, from which the area of European soil classified "at risk" (final S < 0.75, i.e. an expected mortality of at least 25%) is computed for each treatment and year. The resulting time series (1950–2026) is mapped to produce the final Europe-wide comparison of thermal risk under Control versus PEC-mix pesticide exposure.

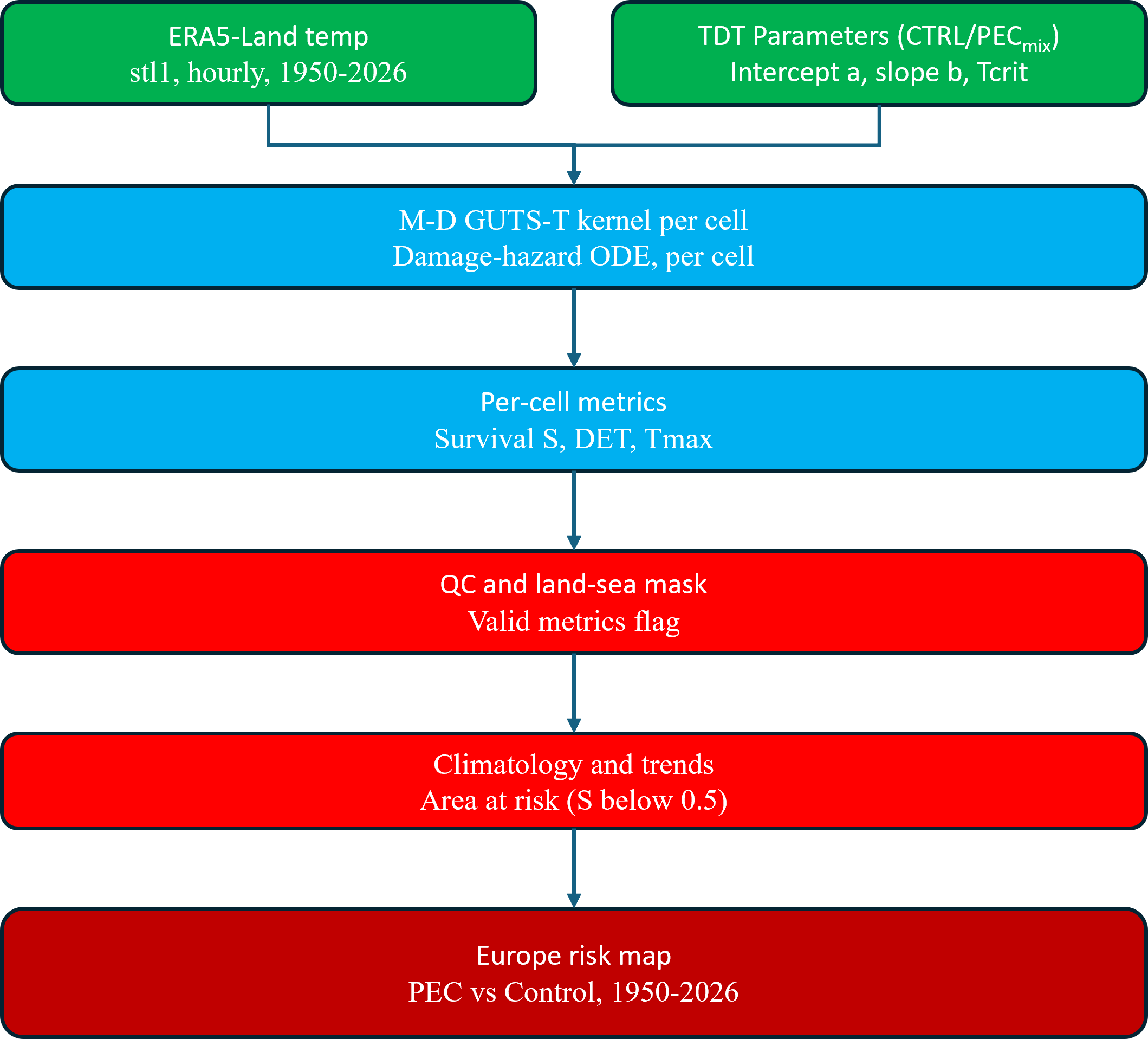

Supplementary Text S2: Internal concentrations & BAFs

Internal concentrations were measured across the exposure experiments to improve the mechanistic understanding and to differentiate between temperature effects on toxicokinetic and toxicodynamic processes.

Because the time to reach steady state (20 °C) has been determined to be < 0.9 d for all the five pesticides ^1^, no extensive kinetic measurements were performed. Instead, internal concentrations were measured at the end of the pre-exposure (2 d) and after 5 h at 32.5 °C during the TDT experiment (Fig. S3). Absolute tissue concentrations across the exposure treatments (single EC_10_, EC_10,mix_ and PEC_mix_) varied by two orders of magnitude – proportional to the exposure concentration. Steady state BAF (calculated as the ratio between biota concentration and soil concentration) after the 2 d of exposure (SI B) was generally independent of exposure concentration and mixture (overlapping uncertainties), and similar to a previous study that followed the full toxicokinetics of the EC_10_ mixture at 20 °C ^1^. Because the time to reach steady state (20 °C) has been determined to be < 0.9 d for all the five pesticides ^1^, no extensive kinetic measurements were performed. Instead, internal concentrations were measured at the end of the pre-exposure (2 d) and after 5 h at 32.5 °C during the TDT experiment (Fig. S3). Absolute tissue concentrations across the exposure treatments (single EC_10_, EC_10,mix_ and PEC_mix_) varied by two orders of magnitude – proportional to the exposure concentration. The steady state BAF (calculated as the ratio between biota concentration and soil concentration) after the 2 d of exposure (Data S12) was generally independent of exposure concentration and mixture (overlapping uncertainties), and similar to a previous study that followed the full toxicokinetics of the EC_10_ mixture at 20 °C ^1^.

The exposure at 32.5 °C (5 h) caused an increase in tissue concentrations up to a factor of three (pirimicarb) for most compounds, but a decrease by a factor of two for difenoconazole. This discrepancy may be a result of an imbalance of uptake, elimination and biotransformation rate constants that may be affected differently by temperature. For instance, a previous study has demonstrated an inhibition of biotransformation of collembolans if critical temperatures are crossed ^21^. As the time of sampling was close to the LT_50_s for that temperature (Data S4) it is likely that physiological function was affected.

Internal concentrations of pre-exposed collembola during the ramp experiment (Fig. S4) remained generally stable, except for an increase in metabolite concentration during the second ramp for pirimicarb.

Temperature consistent BAFs indicate that toxicokinetic rate constants (uptake as well as elimination and transformation) were proportionally affected by temperature . Consequently, this excludes toxicokinetics as a main driver of the observed phenomenon of reduction in *T_c_*, and toxicokinetics were not prioritized for further analysis. Because the TKTD model (Mangold-Döring damage–repair model) in the present study focuses on damage through temperature, the chemical exposure scenario is treated as a treatment factor (Fig. S1). Therefore, no internal concentrations are fed into the TKTD model.

Fig. S3. Internal (tissue) concentrations of the five parent compounds and metabolites under single-substance versus mixture exposure, pre-heat baseline (d0) and after acute heat exposure (d5).

Internal concentration (mg kg^-1^ _ww_, mean ± SE) is shown for each of the five parent compounds under three exposure scenarios: single-substance (EC_10_ reproduction), EC_10,mix_ (combined, high concentration), and PEC_mix_ (combined, low concentration), at d0 (pre-exposure, 2 d) and d5 (5 h at 32.5 °C). Bars are stacked by contribution: parent compound (blue) and the sum of all corresponding biotransformation products (metabolite, orange). Note that panels use independent y-axis scales per compound to accommodate differing absolute concentration ranges.

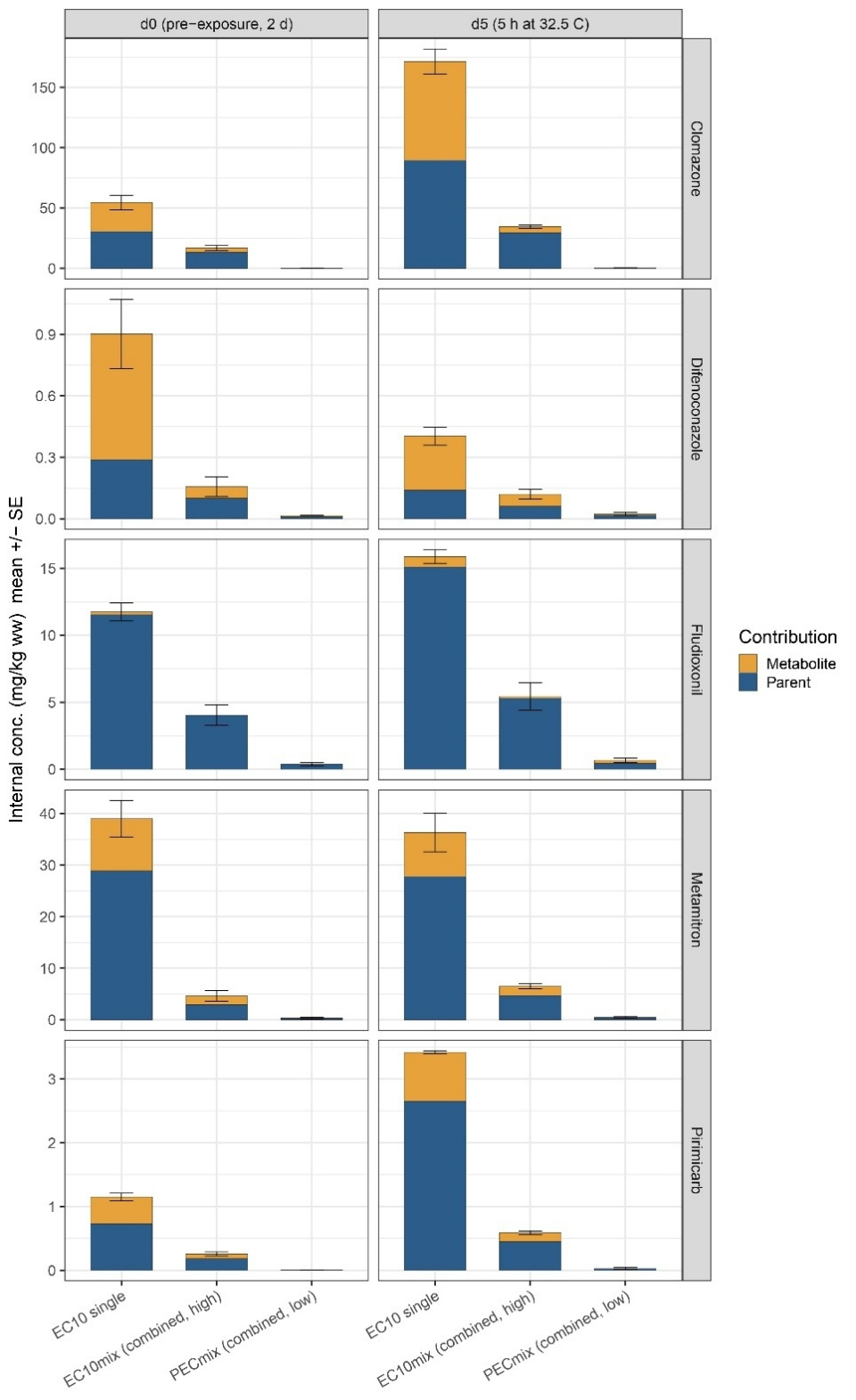

Fig. S4. Internal (tissue) concentrations of parent compounds and their individual biotransformation products across the cyclic ramp heatwave simulation, PEC_mix_ treatment.

Internal concentration (mg kg^-1^ _ww_, mean ± SE) is shown per compound at each of five sampling tiers (TT1–TT5), each measured at the end of its respective temperature phase (cold, 22 °C or warm, 31.5 °C; warm phases shaded). Solid lines denote parent compounds; dashed lines denote individual biotransformation products (BTPs), each named and colored separately rather than pooled. Panels are faceted per parent compound with independent y-axis scales to accommodate differing absolute concentration ranges across compounds.

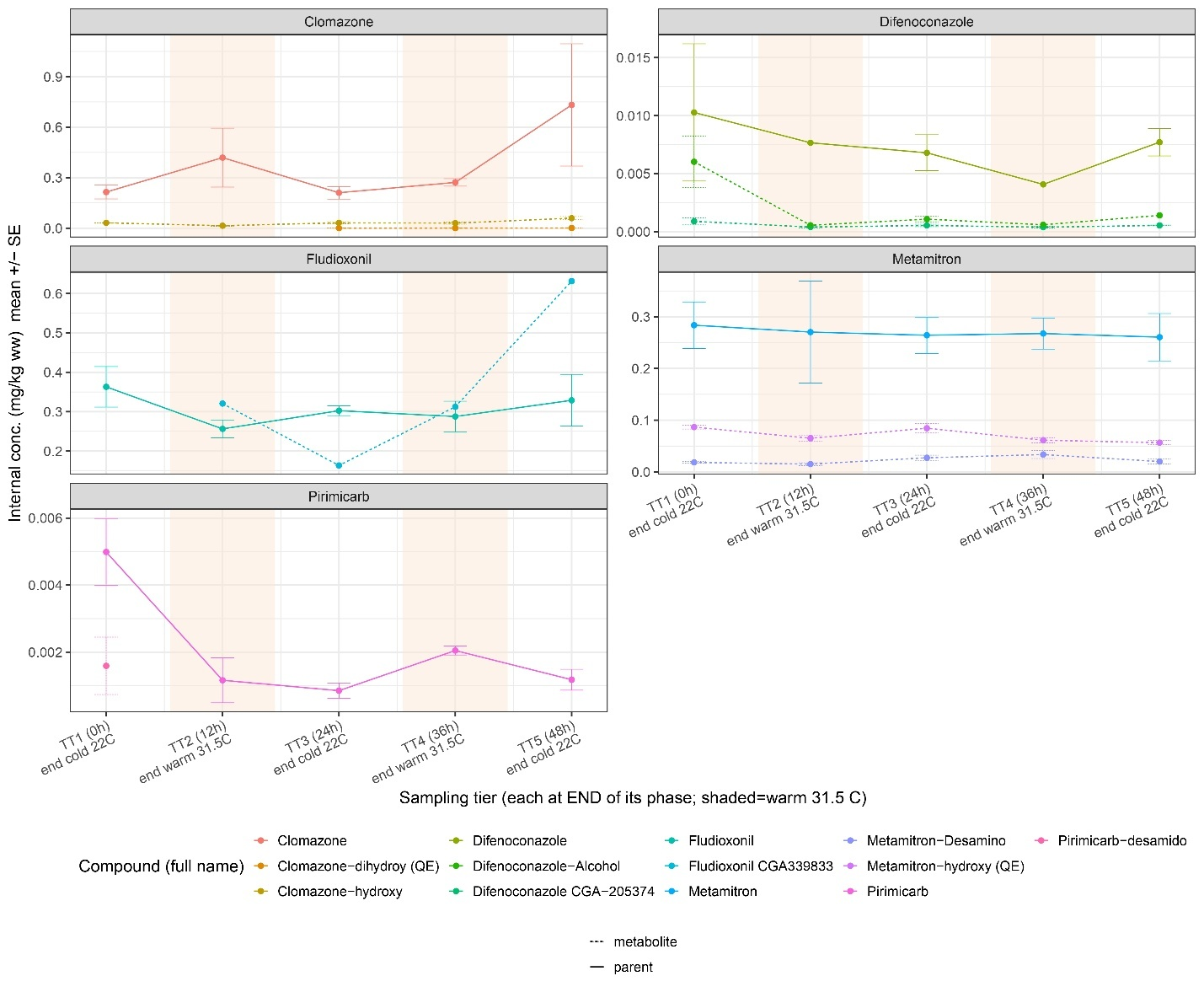

Fig. S5. Time-to-death curves for each treatment across the tested temperature range, with best-fit concentration-time-response model per panel.

Points show observed survival probability (open/filled circles, mean ± SE; grey points show individual replicate observations) as a function of exposure time (min, log scale) at each nominal test temperature (columns, 31.5–37 °C). Rows show Control and the seven treatments (five single-substance formulations, EC_10,mix_, PEC_mix_). Red curves indicate a Weibull model was selected, blue curves indicate a log-logistic model was selected. Panels with duplicate temperatures (e.g., Control 36.0 °C, 37.0 °C) represent separate experimental replicates fitted independently.

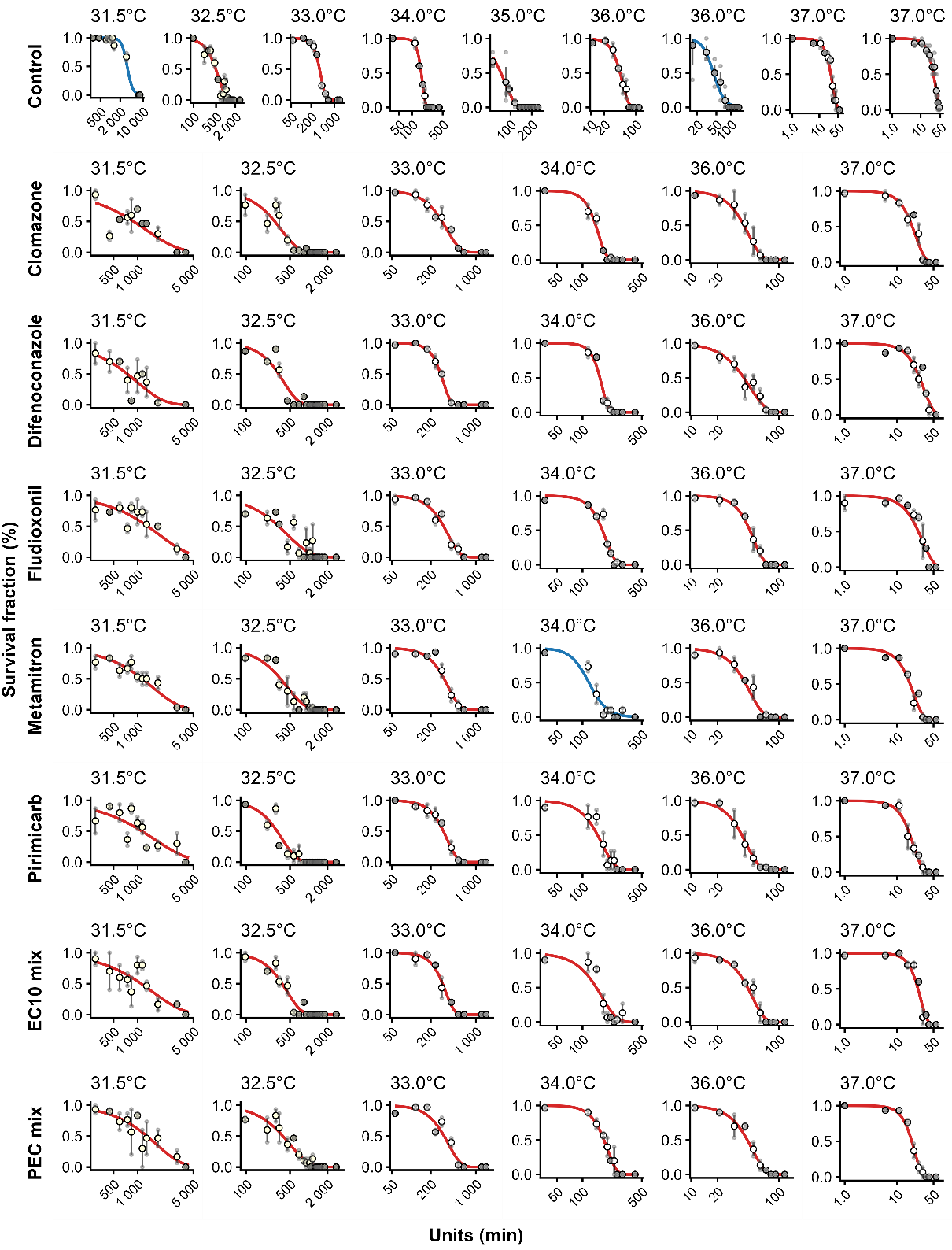

Fig. S6. Segmented regression of LT50 against temperature for Control and eight treatments.

Lt50 is plotted against nominal test temperature (°C) for Control and each of the seven treatments (five single-substance formulations, EC_10,mix_, PEC_mix_). Points show Lt_50_ estimates from independent dose-response models fit per temperature; shaded ribbons show 95 % CI of the regression. A segmented (piecewise linear) regression was fitted to each treatment via Davies' test for a change in slope. Only Control showed a statistically significant breakpoint (dashed vertical line, *T_c_* = 32.60 °C [95 % CI: 32.07, 33.12], Davies p = 0.012), with a steep pre-breakpoint slope (−0.82) and a shallower post-breakpoint slope (−0.28). All eight treatments were statistically linear across the tested range (Davies p ≥ 0.057 in all cases); slopes shown for these are from a forced piecewise fit and are not evidence of a genuine breakpoint. R^2^ and p-value in each panel refer to the fitted regression (linear for treatments, segmented for Control). Because only one tested temperature lies below the control breakpoint, the position of the transition is poorly constrained by these data; *T_c_* values used for modeling were instead derived from the graduated-ramp T_99_ (table S12).

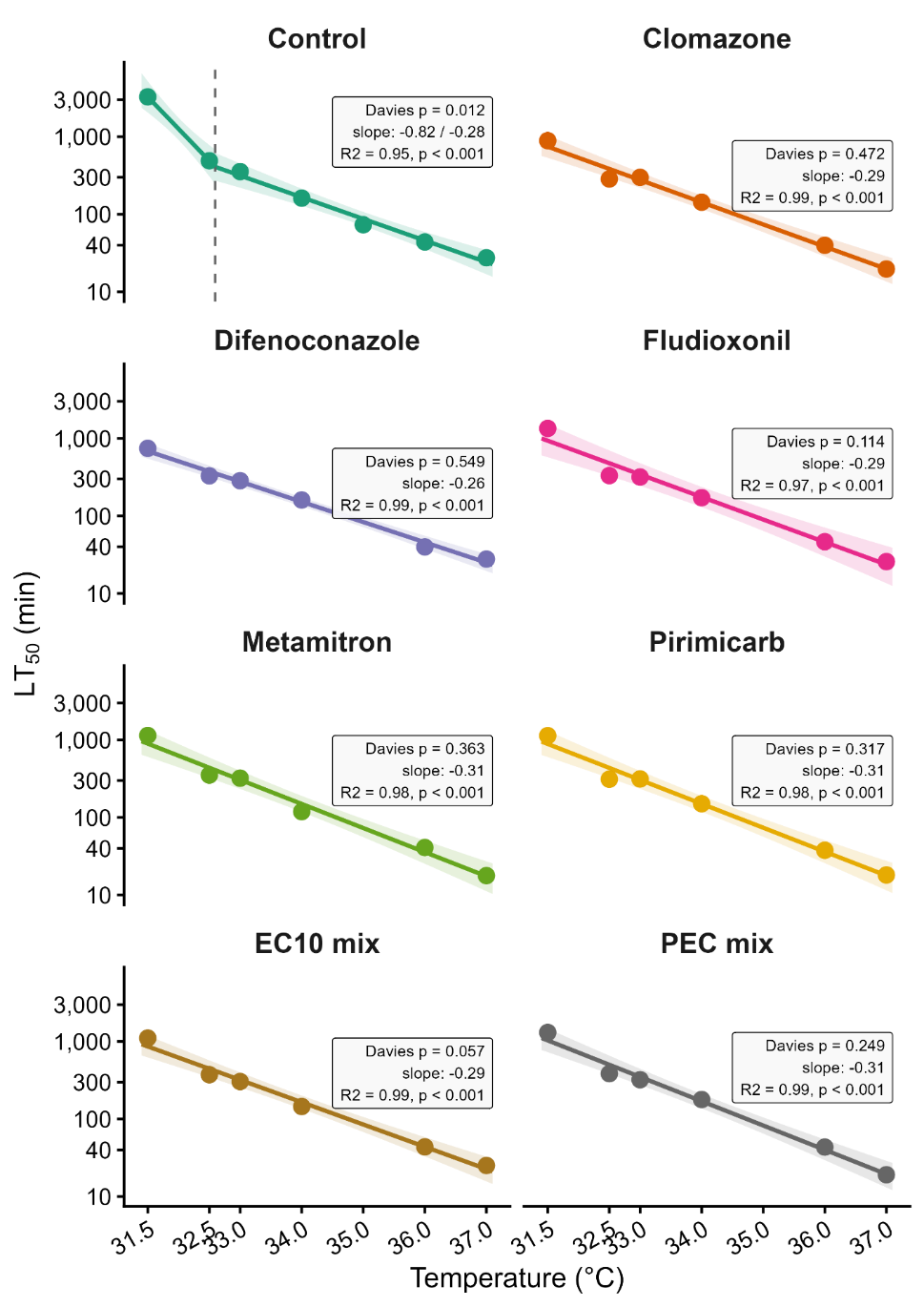

Table S12. Critical thermal limits (T_c_) for Control and PEC_mix_ during the graduated ramp assay, determined by generalized linear model (GLM).

Tc was calibrated from the graduated-ramp T_99_ survival threshold using a quasibinomial GLM (survival as a function of target temperature). T_99_, T_95_ and T_50_ denote the temperature at which 99 %, 95 % and 50 % survival probability was reached, respectively, with 95 % CI in brackets. Shift gives the difference between PEC_mix_ and Control at each threshold, with 95 % CI. *T_c_* used for M-D model calibration corresponds to T_99_ of this GLM.

| Test | Threshold | Control (degC)  95% CI | PEC_mix_ (degC)  95% CI | Shift (degC) |
| --- | --- | --- | --- | --- |
| Graduated Ramp | T99 (p=0.99) | 31.8  [31.4, 32.2] | 30.3  [29.6, 31] | -1.5  [-2.3, -0.74] |
|  | T95 (p=0.95) | 32.3  [32.1, 32.5] | 31.2  [30.7, 31.6] | -1.1  [-1.6, -0.65] |
|  | T50 (p=0.50) | 33.1  [32.9, 33.3] | 32.7  [32.6, 32.8] | -0.4  [-0.64, -0.17] |

Table S13. Observed-versus-predicted survival for the Mangold-Döring (MD) (repair) model, graduated and cyclic ramp assays, by treatment.

Slope and intercept describe a linear regression of observed on model-predicted survival probability, with 95 % CI in brackets; R^2^ and p refer to this regression. n is the number of observations per treatment. The Wald test jointly evaluates H_0_: intercept = 0 and slope = 1, i.e. perfect agreement between observed and predicted survival; p < 0.05 indicates a significant deviation from perfect prediction.

| Ramp type | Treatment | n | Slope  95% CI | intercept | R2 | p | Wald W (intercept=0, slope=1) | Wald p |
| --- | --- | --- | --- | --- | --- | --- | --- | --- |
| Graduated Ramp | Control | 59 | 1.0  [0.75, 1.3] | -0.04 | 0.5 | <0.001 | 2.5 | 0.29 |
| Graduated Ramp | PEC mix | 60 | 0.94  [0.75, 1.1] | -0.006 | 0.63 | <0.001 | 5.7 | 0.06 |
| Cyclic Ramp | Control | 62 | 1.3  [0.85, 1.8] | -0.37 | 0.34 | <0.001 | 33 | <0.001 |
| Cyclic Ramp | PEC mix | 63 | 0.6  [0.46, 0.74] | 0.26 | 0.56 | <0.001 | 42 | <0.001 |

Fig. S7. Observed versus fitted/predicted survival, quasibinomial GLM (top) and Mangold-Döring (MD) damage-repair-hazard model (bottom), for the cyclic and graduated ramp assays.

Each point is one Treatment × time point (cyclic ramp) or Treatment × target temperature (graduated ramp) observation; GLM-fitted or MD-predicted survival probability (y-axis) is plotted against observed survival (x-axis), split by Control (green circle) and PEC_mix_ (orange triangle) and by ramp type (columns). Dashed line = 1:1 (perfect fit/prediction). Solid colored lines show the linear regression fit on observed survival per treatment, with slope, intercept, R² and p reported in-panel. The GLM (top) is the quasibinomial regression fitted directly to each dataset (survival ~ Treatment × time_days or Treatment × target_T) and so represents an empirical, within-dataset fit; the MD model (bottom) is the independent, process-based damage-repair-hazard model. Note the difference in fit quality between panels: the GLM tracks observed survival closely by construction, the MD model showed a good prediction, in line with the first and second criteria of the EFSA guidelines for the quantitative performance of GUTS models ^22^. PEC mix under the cyclic ramp (NRMSE = 0.16) compared to Control (NRMSE = 0.1), while both treatments track more closely for the graduated ramp (NRMSE, Control = 0.08 and PEC_mix_ =0.17).

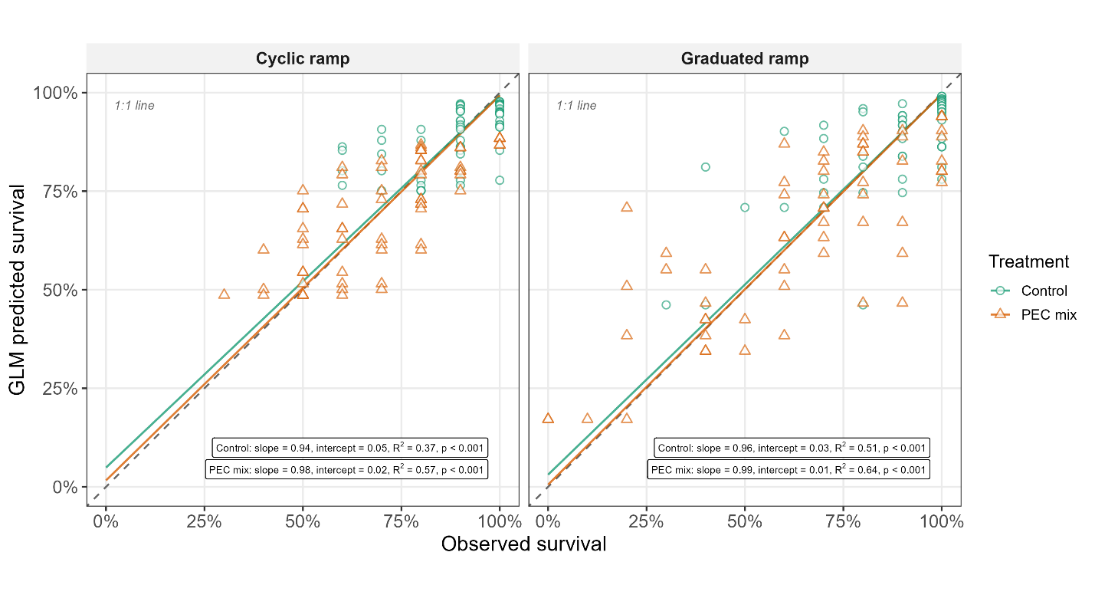

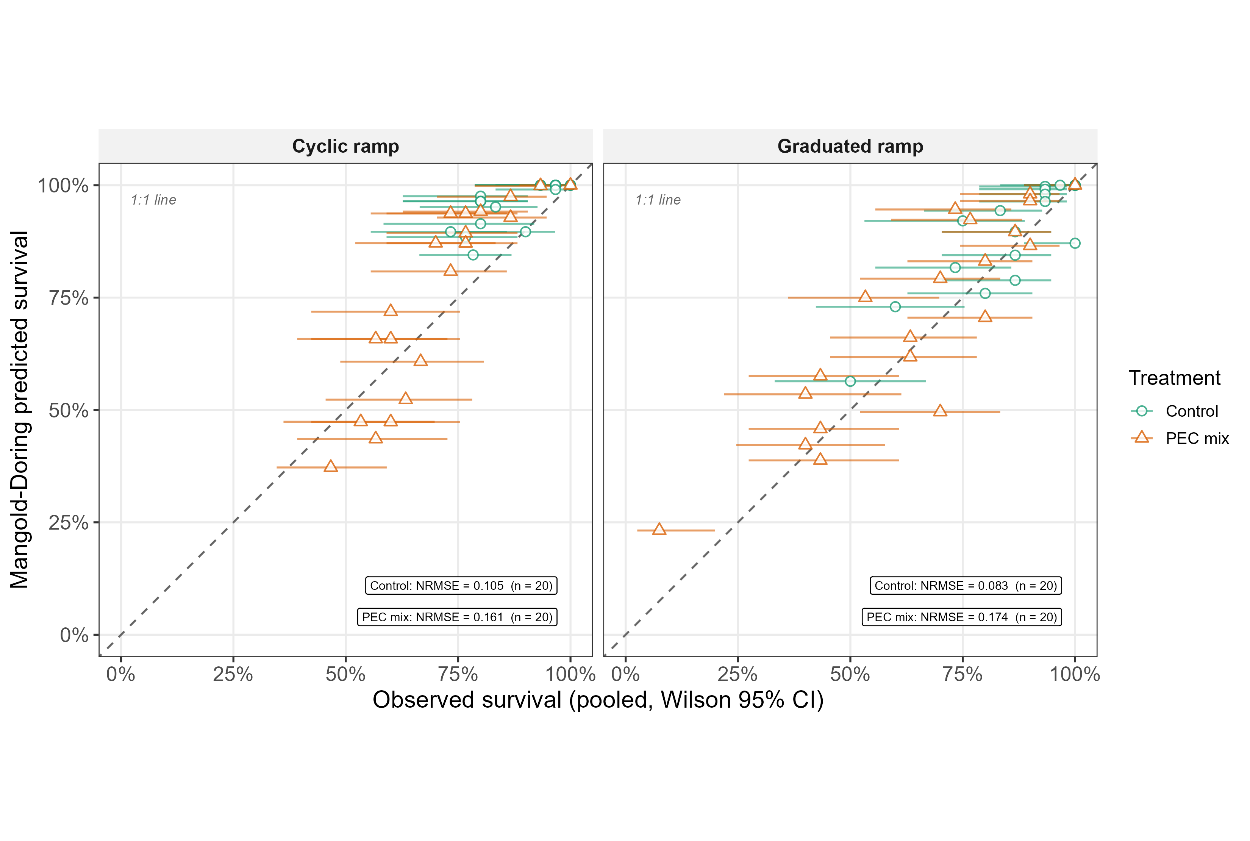

Table S14. Pairwise odds ratios (Control / PEC_mix_ survival odds) across the cyclic ramp heatwave simulation.

Odds ratio (OR) and SE are from BH-adjusted pairwise contrasts of a quasibinomial GLM (survival ~ Treatment × time_days); 95 % CI was computed via the delta method on the log-OR scale and validated against the reported z-ratio at each time point. OR > 1 indicates higher odds of survival in Control relative to PEC_mix_. The Treatment × time_days interaction was not significant (F = 1.17, p = 0.28), consistent with the narrow range of OR (4.41–5.50) across all eight tested time points; the lower 95 % CI bound never fell below 2.60, and no time point crossed unity (all p < 0.001).

| Time (days) | Odds ratio  95% CI | SE | z | p |
| --- | --- | --- | --- | --- |
| 0 | 5.5  [2.6, 12] | 2.1 | 4.5 | <0.001 |
| 0.33 | 5.28  [2.7, 10.5] | 1.8 | 4.8 | <0.001 |
| 0.46 | 5.21  [2.7, 10] | 1.7 | 4.9 | <0.001 |
| 0.58 | 5.1  [2.7, 9.6] | 1.7 | 5.1 | <0.001 |
| 1.1 | 4.83  [2.8, 8.3] | 1.3 | 5.8 | <0.001 |
| 1.3 | 4.68  [2.9, 7.6] | 1.2 | 6.2 | <0.001 |
| 1.6 | 4.5  [2.9, 7.1] | 1.0 | 6.7 | <0.001 |
| 1.8 | 4.4  [2.9, 6.6] | 0.91 | 7.2 | <0.001 |

Fig. S8. Mechanistic basis of heatwave-amplified mortality risk at a representative European grid cell (central Italy, 41.3°N/13.8°E, July 2026).

Example illustrating the mechanistic basis of the Europe-wide risk projections (main Figure 8) at a single, representative 0.1° ERA5-Land grid cell (central Italy, 41.3°N, 13.8°E), Historical scenario, July 2026. (A) Hourly soil temperature (ERA5-Land, 0–7 cm layer, "stl1") at this cell over the month, with the treatment-specific critical temperature (T_c_) derived from the TDT regression shown as dotted horizontal lines (Control = 31.8 °C; PEC mixture = 30.3 °C) and the first crossing of each threshold marked with a vertical dotted line and point. (B) Predicted survival (%) over the same period from the MD damage-repair-hazard model, driven by the temperature series in (A) using the treatment-specific TDT-regression parameters; survival is calculated as S = exp(–H), where H is cumulative hazard. (C) Corresponding accumulated physiological damage (D) from the same model; D = 1 represents the homeostatic baseline (repair balances damage accrual) and D = 2 corresponds to one lethal-dose increment. This cell was selected from the full set of ~105,000 valid European land grid cells simulated for July 2026 as one exhibiting a pronounced treatment contrast while Control damage remained comparatively limited (final predicted survival: Control 98%, PEC mixture 29%), to visualize the mechanism underlying the spatial risk differences shown in the main map. It is a single illustrative example and does not represent the full range of outcomes across Europe.

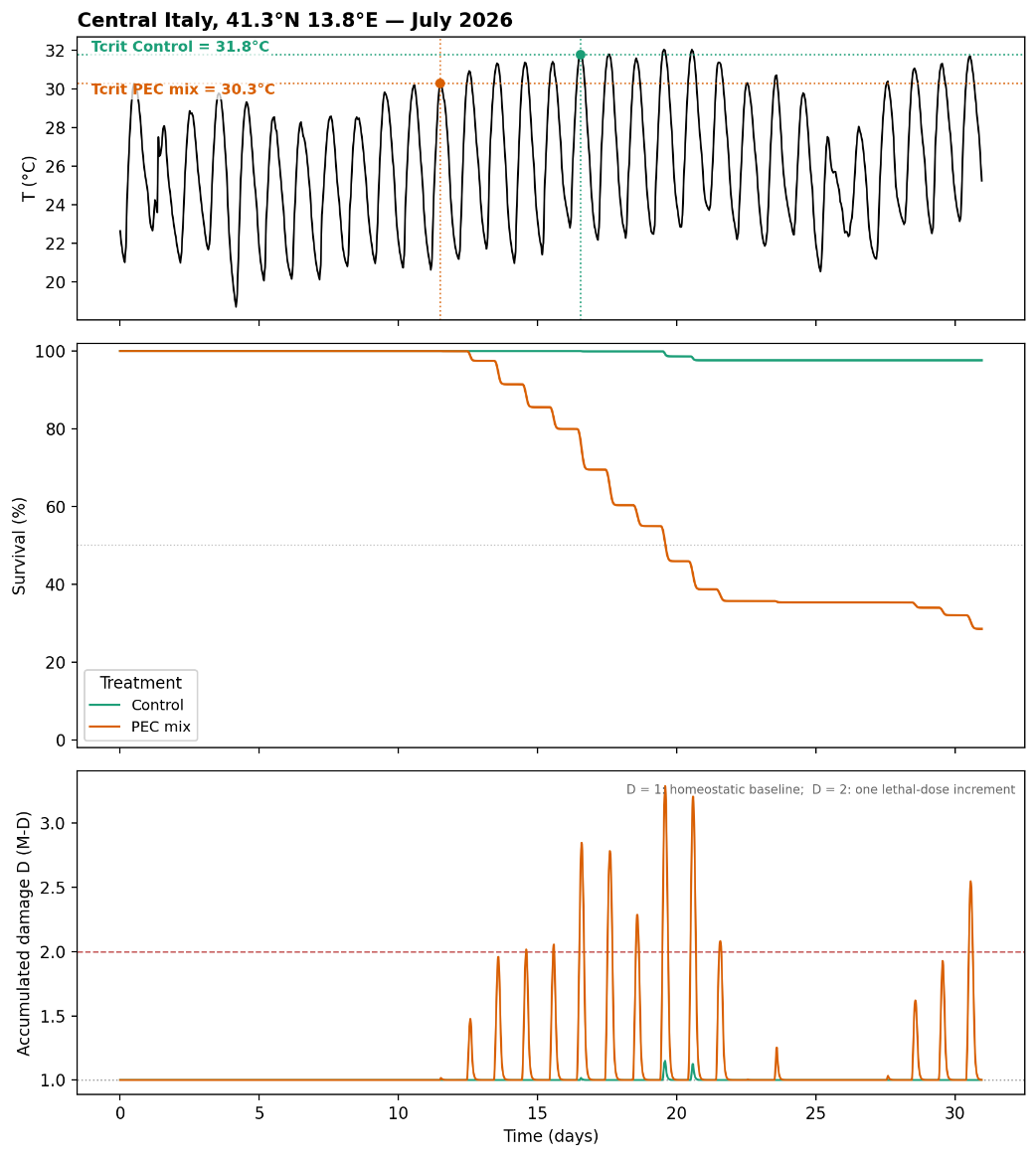

Fig. S9. Pesticide-driven excess heat mortality across Europe at the 50% mortality threshold (July, ERA5-Land, 0.1° grid, 1950–2026).

As main Fig. 8, but with the mortality threshold raised from 25% to 50%. Panels (**A**) and (**C**) are identical to Fig. 8A and 8C: the DET fields and the area-weighted excess-DET series do not depend on the threshold. (**B**) Mean pesticide-driven excess DET (PEC_mix_ minus control) over the 77-year record, excluding cells where heat alone already causes ≥50% control mortality (beige); as in Fig. 8B this mask is for display only and enters no calculation. Note that the color scale reaches 9 D·days here against 3 D·days in Fig. 8B, because the less restrictive mask retains the hottest cells. Grey hatching: cells beyond the calibrated TDT range (July maximum >38 °C in most years). (**D**) Additional land area crossing the 50%-mortality risk threshold, with its ordinary-least-squares trend. Raising the threshold reduces the absolute pesticide-attributable area but leaves the effect intact: in 2026 the PEC_mix_-minus-control gap is 328,012 km^2^ (control 1,456,294 km^2^; PEC_mix_ 1,784,307 km^2^), against 392,839 km^2^ at the 25% threshold, and the gap widens by +9,479 km² decade^-1^ (p = 0.016; HAC p = 0.012) against +12,612 km^2^ decade^-1^ at 25%. The shared excess-DET trend is +0.24 D·days decade^-1^ (p < 0.001), against a background warming of +0.23 °C decade^-1^ (p < 0.001). Trend statistics for both figures are given in table S15.
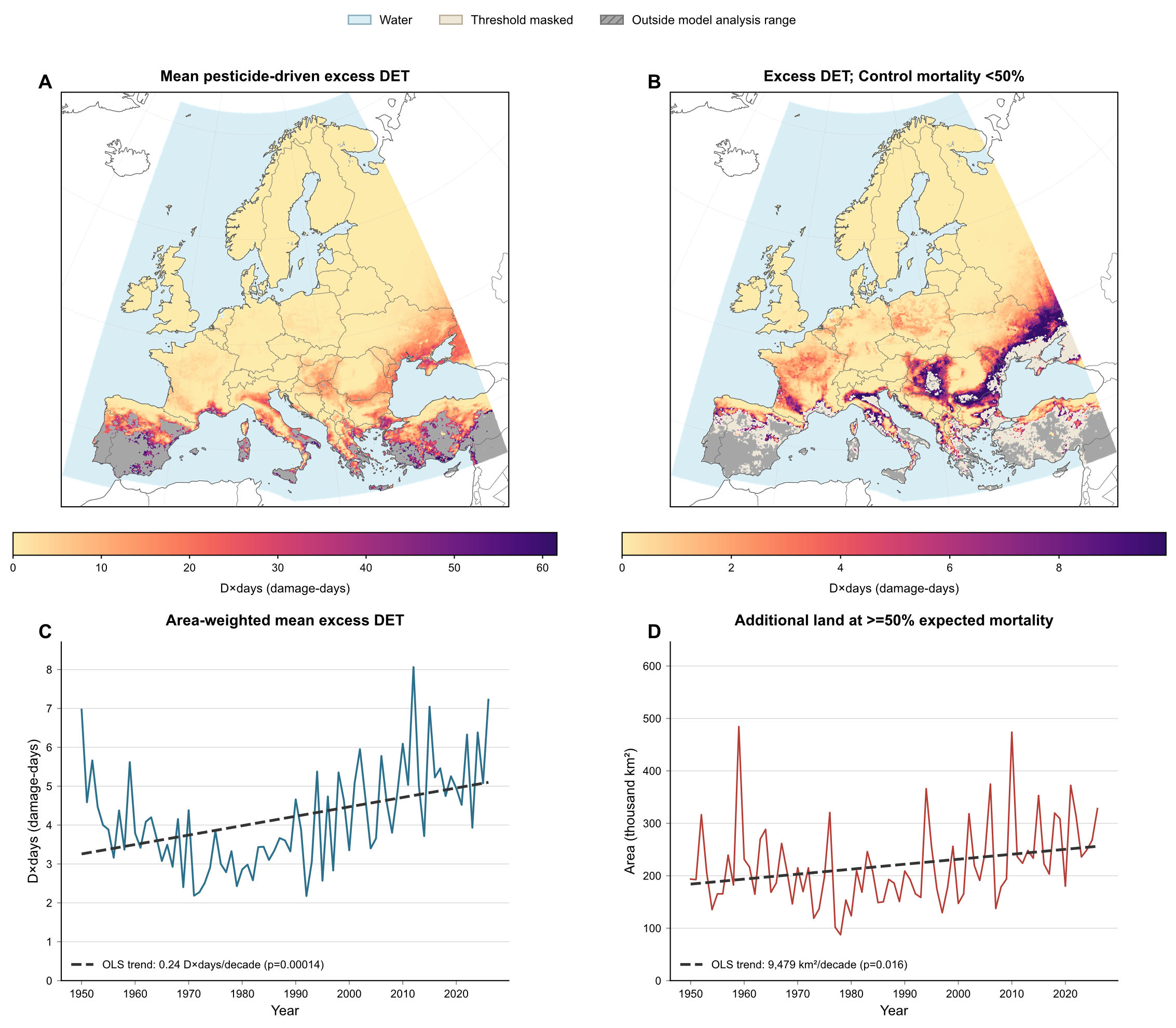

Table S15. Temporal trends statistics underlying Fig. 8 and fig. S9, July 1950–2026.

Slopes and 95% confidence intervals are from ordinary least squares on annual values, n = 77 years throughout. HAC p is from Newey–West standard errors (lag 2), which account for temporal autocorrelation in the annual series; the Theil–Sen slope and Mann–Kendall p are distribution-free robustness checks. "Land at risk" is the area whose expected July mortality equals or exceeds the stated threshold, and "gap" is PEC_mix_ minus control. Theil–Sen slopes agree with OLS to within 6% for every metric and all Mann–Kendall tests remain significant, so the low R^2^ of the land-at-risk series reflects large interannual variance rather than dependence on a few extreme summers: removing the five largest years from the ≥25% gap series still gives +10,912 km^2^ decade^-1^ (p = 0.004).

| Metric | Slope decade⁻¹ | 95% CI | R² | OLS p | HAC p | Theil–Sen | M–K p |
| --- | --- | --- | --- | --- | --- | --- | --- |
| Excess DET, PEC_mix_ − control  (Fig. 8C, S9C) | +0.242 D·days | 0.122 – 0.363 | 0.177 | <0.001 | 0.004 | +0.247 | <0.001 |
| July soil T_max_ | +0.235 °C | 0.134 – 0.336 | 0.222 | <0.001 | <0.001 | +0.242 | <0.001 |
| Land at risk ≥25%, control | +46,522 km² | 21,386 – 71,658 | 0.153 | <0.001 | 0.004 | +45,918 | <0.001 |
| Land at risk ≥25%, PEC_mix_ | +59,134 km² | 26,221 – 92,047 | 0.146 | <0.001 | 0.003 | +56,166 | <0.001 |
| Land at risk ≥25%, gap (Fig. 8D) | +12,612 km² | 3,023 – 22,201 | 0.084 | 0.011 | 0.007 | +11,871 | 0.005 |
| Land at risk ≥50%, control | +39,581 km² | 18,286 – 60,875 | 0.155 | <0.001 | 0.005 | +38,217 | 0.001 |
| Land at risk ≥50%, PEC_mix_ | +49,060 km² | 21,534 – 76,585 | 0.144 | <0.001 | 0.004 | +49,383 | <0.001 |
| Land at risk ≥50%, gap (fig. S9D) | +9,479 km² | 1,790 – 17,168 | 0.074 | 0.016 | 0.012 | +9,105 | 0.007 |

Supplementary Text S3: Cross-study comparison of heat-tolerance loss.

To place our results in a broader context, we compiled published estimates of pesticide-induced loss of heat tolerance^23^, expressed as a °C-equivalent shift relative to an unexposed control, across two evidence groups. For aquatic invertebrates and fish, we compiled ten published studies reporting critical thermal maximum (CT_max_) under chlorpyrifos, endosulfan, or cyfluthrin exposure, and took the CT_max_ difference from control for each study (Supplementary table S16). For terrestrial Collembola, we combined our own seven static thermal-death-time (TDT) treatments with four treatments (fluazinam and copper)^24^, converting each to a °C-equivalent Lt_50_ shift at that study's lowest tested temperature using its own TDT slope (Supplementary table S17). We report a mean and standard deviation for each evidence group (10 aquatic studies; 11 terrestrial treatments), and an overall mean calculated as the unweighted average across all 21 individual studies and treatments combined (Supplementary table S18).

Table S16. Aquatic invertebrates and fish: loss of critical thermal maximum (CTmax)

Loss of critical thermal maximum (CT_max_) in aquatic invertebrates and fish exposed to chlorpyrifos, endosulfan, or cyfluthrin, compiled from ten published studies; values are means ± SD relative to control.

| Study | Taxon | Compound | n records | Mean loss of CTmax (°C) | SD (°C) | Endpoint |
| --- | --- | --- | --- | --- | --- | --- |
| Delnat et al. 2019 ^25^ | *Culex pipiens (mosquito, larva)* | chlorpyrifos | 3 | 3.87 | 1.08 | CT_max_ loss (warming-ramp assay) |
| Janssens et al. 2018 ^26^ | *Coenagrion puella (damselfly)* | chlorpyrifos | 3 | 1.26 | 0.44 | CT_max_ loss (warming-ramp assay) |
| Janssens et al. 2021^26^ | *Ischnura elegans (damselfly)* | chlorpyrifos | 4 | 0.94 | 0.94 | CT_max_ loss (warming-ramp assay) |
| Patra et al. 2007 | *4 freshwater fish species* | chlorpyrifos | 4 | 4.13 | 1.41 | CT_max_ loss (warming-ramp assay) |
| de Beeck et al. 2017 | *Ischnura elegans (damselfly)* | chlorpyrifos | 4 | 0.52 | 0.30 | CT_max_ loss (warming-ramp assay) |
| de Beeck et al. 2018a | *Ischnura pumilio (damselfly)* | chlorpyrifos | 2 | 0.16 | 0.03 | CT_max_ loss (warming-ramp assay) |
| de Beeck et al. 2018b^27^ | *Ischnura elegans (damselfly)* | chlorpyrifos | 8 | 0.29 | 0.21 | CT_max_ loss (warming-ramp assay) |
| Kumar et al. 2014^28^ | *Chanos chanos (fish)* | endosulfan | 1 | 2.43 | n/a (single record) | CT_max_ loss (warming-ramp assay) |
| Patra et al. 2007^29^ | *4 freshwater fish species* | endosulfan | 4 | 3.70 | 0.92 | CT_max_ loss (warming-ramp assay) |
| Heath et al. 1994^30^ | *Pimephales promelas (fish)* | cyfluthrin | 2 | 2.20 | 0.85 | CT_max_ loss (warming-ramp assay) |
| Mean |  |  | 35 | 1.95 | 1.54 | CT_max_ loss (warming-ramp assay) |

Table S17. Terrestrial loss of heat tolerance, by study and substance

Loss of heat tolerance (Lt_50_ shift) under pesticid exposure, are means ± SD.

| Study | Substance group | Compound(s) | n treatments | Mean loss (°C) | SD (°C) | Endpoint |
| --- | --- | --- | --- | --- | --- | --- |
| This study | *Pesticides (single compounds and mixtures)* | PEC mix, EC10 mix, Metamitron, Pirimicarb, Fludioxonil, Clomazone, Difenoconazole | 7 | 1.66 | 0.42 | Lt_50_ shift (static, own lowest tested temperature) |
| Wehrli et al. 2025 ^24^ | *Fluazinam (fungicide)* | LUFA 2 mg/kg, LUFA 10 mg/kg | 2 | 0.62 | 0.13 | Lt_50_ shift (static, own lowest tested temperature) |
| This study | *Pesticide mixture, cross-validation* | PEC mix | 1 | 1.51 | - | Dynamic-ramp Tcrit (T_99_ shift) - independent method |
| Delnat et al. 2019 ^25^ | *Culex pipiens (mosquito, adult)* | chlorpyrifos | 6 | 2.17 | 1.17 | CT_max_ loss (warming-ramp assay) |
| Mean |  |  | 16 | 1.7 | 0.88 |  |

s

Table S18. Overall comparison across aquatic and terrestrial ectotherms

Mean loss of heat tolerance by evidence group, with the overall mean pooled across all 21 individual treatments.

| Evidence group | Basis | Mean loss of heat tolerance (°C) | SD (°C) |
| --- | --- | --- | --- |
| Aquatic invertebrates and fish (CT_max_ loss) | Mean of 10 study means | 1.95 | 1.54 |
| *Folsomia candida*, springtail (Lt_50_-based shift) | Mean of 10 treatments (this study + companion, incl. dynamic-ramp; copper excluded) | 1.50 | 0.53 |
| Mosquito, adult (*Culex pipiens*), terrestrial reclassification (CTmax loss) | Single study, mean of 6 records | 2.17 | 1.17 |
| Mean |  | 1.72 | 1.13 |
